# Biocomputing and neural network-like capabilities of miRNA networks

**DOI:** 10.64898/2026.12.08.772181

**Authors:** Nikita O. Chernov, Egor S. Korenkov, Maxim P. Nikitin

## Abstract

Biocomputing offers a powerful framework for deciphering how living organisms process information. Although extensive research has established that artificially engineered biomolecules can implement sophisticated circuits, biocomputing systems based on endogenous molecules have been restricted to niche cases. Here, we show that versatile and complex biocomputing can be achieved using only endogenous molecules – miRNAs, with free mRNA levels serving as the computational output. This is enabled by the recently discovered principle of molecular commutation, an information-processing mechanism based on reversible all-to-all interactions. We find *in silico* that miRNA-to-miRNA interactions provide a broad computational repertoire: from implementing all 16 two-input Boolean functions for the same input and output molecules to performing a benchmark 4-bit square-root calculation, with representative computations validated in vitro. This repertoire even extends beyond Boolean logic: miRNA networks can realize diverse continuous responses in free mRNA levels as a function of input miRNA concentration (e.g., predefined profiles such as *y* = *e*^−*x*^⋅ sin *x* and *y* = *x*^5^). Moreover, miRNA networks can implement neural-network-like computations, as illustrated by the *in silico* construction of an “RNA sommelier” that classifies wines using their physicochemical properties encoded as miRNA concentrations. These findings suggest that, due to the phenomenon of molecular commutation, miRNA networks may constitute an important decision-making layer of the cell, rather than a collection of individual miRNA–mRNA pathways.

## 2. Introduction

Over the past few decades, biocomputing has undergone rapid development^1–4^, with diverse platforms, including networks of reversibly interacting molecules^5,6^, enabling increasingly complex computations. Conceptually, this field can be divided into two primary trajectories: the first encompasses efforts to engineer an alternative to silicon-based computers, while the second aims to decipher fundamental biological mechanisms and harness them for biotechnological or therapeutic applications^2,3,7^. Accordingly, various systems have been developed that process endogenous inputs and can function within living cells^8,9^ – for instance, to identify cancer cells^10^ and modulate gene expression^9^. However, the core “computational” operations within such systems have primarily been executed by artificially designed molecules.

Concurrently, natural systems have also been shown to harbor numerous elements that function as computational units. These examples range from principles of signal propagation in protein networks^11,12^ to identification of concrete computational systems, such as tandem riboswitches^13,14^, allosteric enzymes^15^, cellular regulatory networks^16,17^ and *in vitro* enzyme-based cascades^7,18^. While many of these systems hold substantial biological significance, they can hardly be classified as fully-fledged computational platforms due to two primary limitations. First, the vast majority of them are fundamentally incapable of realizing even the complete set of 16 two-input logic gates^19,20^. More importantly, they all exhibit responses exclusively to highly specific inputs (such as glucose and H_2_O_2_ for the enzymatic gates^18^, or S-adenosylmethionine and B12 coenzyme for the first described tandem riboswitch^13^) and lack tunability; for instance, the implementation of an A AND B gate does not imply that an A AND NOT B gate can be constructed using the same principle. Consequently, none of these niche systems provides a universal and scalable computational framework, as any major changes to the signaling function would require the system as a whole to be redesigned. This raises a broader question of whether nature possesses mechanisms for molecular signaling that can easily adapt their function to any required profile without full-scale reengineering of the components. The presence of such mechanisms could be particularly advantageous in cases where the same cell must adopt different signaling profiles over its lifetime, such as during different stages of differentiation.

In our 2023 paper, we described the discovered “molecular commutation” principle of information processing by experimentally showing that molecular ensembles can efficiently perform increasingly complex computations solely through their all-to-all reversible interactions^5^. It enabled the realization of biomolecular systems ranging from simple logic gates to a square-root calculator using only nine processing oligonucleotides, as well as a simulation of a 572-input AND gate, and diverse continuous signaling profiles, e.g., expressed as algebraic functions such as y = sin(x). Moreover, we also showed experimentally that this mechanism enables even a short oligonucleotide designed for maximal non-complementarity to a target mRNA to manipulate translation levels^5^. Furthermore, follow-up studies by our group and others have shown that such molecular networks can be trained to solve machine-learning tasks^21–23^, and engineered to be independent of temperature and ionic strength or, more generally, programmably dependent on these parameters^6^. Later, in 2025 this information processing principle was partially reiterated and termed as competitive dimerization network computations by other authors^24^.

Unlike many existing biocomputing approaches, molecular commutation does not require any specific structural features in its constituent molecules. We recognized that this property opens a previously unexplored route to computation with natural RNA molecules. Because nucleic acids share a four-letter alphabet and interact through Watson-Crick base pairing, natural RNA ensembles contain numerous weak interactions that can provide an intrinsic substrate for molecular commutation.

Among the most critical classes of such RNAs are short 19-23 nucleotide microRNAs (miRNAs)^25^, which have been widely harnessed in various biocomputing systems as endogenous inputs for cellular profiling^8,10^. Traditionally, they have been conceptualized as “local repressors” that bind to partially complementary target sites on mRNAs – mediated by Argonaute proteins within the RNA-induced silencing complex (RISC) – thereby driving translational arrest and/or mRNA degradation^25^. While pairing within the seed region (nucleotides 2–8 of the miRNA) was initially considered critical, subsequent studies have uncovered numerous examples of non-canonical binding^26–28^, and recent evidence has demonstrated that targeting efficacy is primarily governed by the miRNA-target binding affinity^29^.

Current efforts toward a system-level analysis of miRNA function are largely encapsulated by the competing endogenous RNA (ceRNA) hypothesis^30^. This model posits that two target transcripts (such as mRNAs^31^, pseudogenes^32^, lncRNAs^33^ or circRNAs^34^) can compete for a shared pool of miRNAs; consequently, an upregulation of the first target relieves the repression of the second. However, the ceRNA framework has exclusively focused on the indirect “cross-talk” between targets mediated by miRNAs, without considering direct miRNA-miRNA interactions. This is likely attributable to the long-standing assumption that they are practically impossible, given that cellular miRNAs are typically sequestered by Argonaute proteins.

Nevertheless, the possibility of direct miRNA–miRNA interactions was theoretically predicted as early as the dawn of miRNA research^35^, after which experimental evidence was obtained for miRNA interactions with pri-miRNAs in the nucleus^36–38^, as well as with mature miRNAs in the cytoplasm^39^. miRNA–miRNA duplexes were identified in an Ago-bound form during CLASH sequencing^28^, and it has been suggested that such interactions may involve non-canonical binding mediated by structural features of Ago; however, the precise nature of miRNA–miRNA interactions in the cytoplasm remains unclear^40^. Notably, it has been reported that the pool of miRNAs not bound to Ago proteins in living cells can be substantial^41^. It is further supported by an earlier study^42^ reporting that miRNAs in HeLa cells outnumber Ago proteins by a factor of 13: such an excess may serve as an additional basis for the emergence of direct miRNA–miRNA interactions.

While these observations point to the potential for complex computation through direct miRNA-miRNA interactions, this possibility has remained largely unrecognized. In this work we demonstrate that due to the phenomenon of molecular commutation miRNA networks are capable of computational behavior from realizing discrete logic gates to performing neural-network-like classifications. Thus, to our knowledge, natural miRNA networks constitute the first reported system to enable such complex and versatile computations using only endogenous molecules.

## 3. Results

### 3.1. Simple logic gates as an illustration of miRNA-miRNA interactions

At least 2656 distinct human miRNAs are currently known from databases such as miRBase^43^. It is now widely recognized that full complementarity is not required for nucleic acid interactions, and that the affinity of such interactions depends on the sequences of the interacting partners in a complex manner^5,44^. We used NUPACK^44–46^, a well-established tool in the field, to estimate pairwise affinities among known miRNAs and found that they form a dense interaction network. For example, 25% of miRNAs show strong binding (Kd < 10^-10^ M) to more than 100 other miRNAs. Throughout the work, we demonstrate that such a network, and such a high density of interactions, can implement computations of increasing complexity. The presence of specific miRNAs from this set, as well as their concentrations, can vary substantially across cell types within the same organism, or even across different states of the same cell. As a first step, we asked whether computations, e.g., logic gates, can be realized simply by selecting subsets of miRNAs from this database and adjusting their concentrations.

The primary biological function of miRNAs is generally considered to be the regulation of gene expression through their binding to mRNA regions, followed by mRNA deactivation^25^. Although the deactivation mechanism is complex and may require additional factors, such as the presence of preformed RISC complexes, miRNA–mRNA binding itself is a necessary condition. We therefore define the output of the logic gates as the concentration of a certain mRNA not bound to any miRNA, that is, the concentration of “active” mRNA. Accordingly, in each logic gate, a fragment of a given mRNA is used as the “output” oligonucleotide, and all other components are miRNAs.

The simplest examples of logic gates are YES and NOT-gates, and their implementations via the molecular commutation principle^5^ are shown in Fig. 1a. For instance, in a YES gate, the input oligonucleotide I (miRNA) interacts with the quencher oligonucleotide Q (also miRNA), which in turn binds the output oligonucleotide S (fragment of mRNA), whereas the interaction between S and I is very weak. In the absence of input, S is predominantly bound to Q, resulting in a low output (mRNA “deactivated”). When the input I is introduced, it forms a Q-I complex, thereby partially releasing S into its free form and producing a high output (mRNA is “active”). An important distinction between this approach and the better-known strand displacement mechanism is that, at relatively low binding affinities (Kd ∼ 0.1 nM), the kinetics of duplex exchange are sufficiently fast^6^, and the displacement of Q from the SQ complex is driven by its higher affinity for I. The reaction is thus intrinsically fast enough to proceed without toeholds or other engineered features designed to accelerate it. The introduction of an additional oligonucleotide into this system converts it into a NOT-gate: in this configuration, the third oligonucleotide serves as a mediator M, and the input is a fourth oligonucleotide. Its addition results in M binding, which subsequently releases a quantity of Q, leading to a decrease in the concentration of free S. from miRBase described as functionally significant in miRDB; 1041 miRNAs and isomiRs found in HEK293T cells according to Kraus et al.^47^; number of gates accounting for the concentrations of the participating molecules

**Figure 1.**
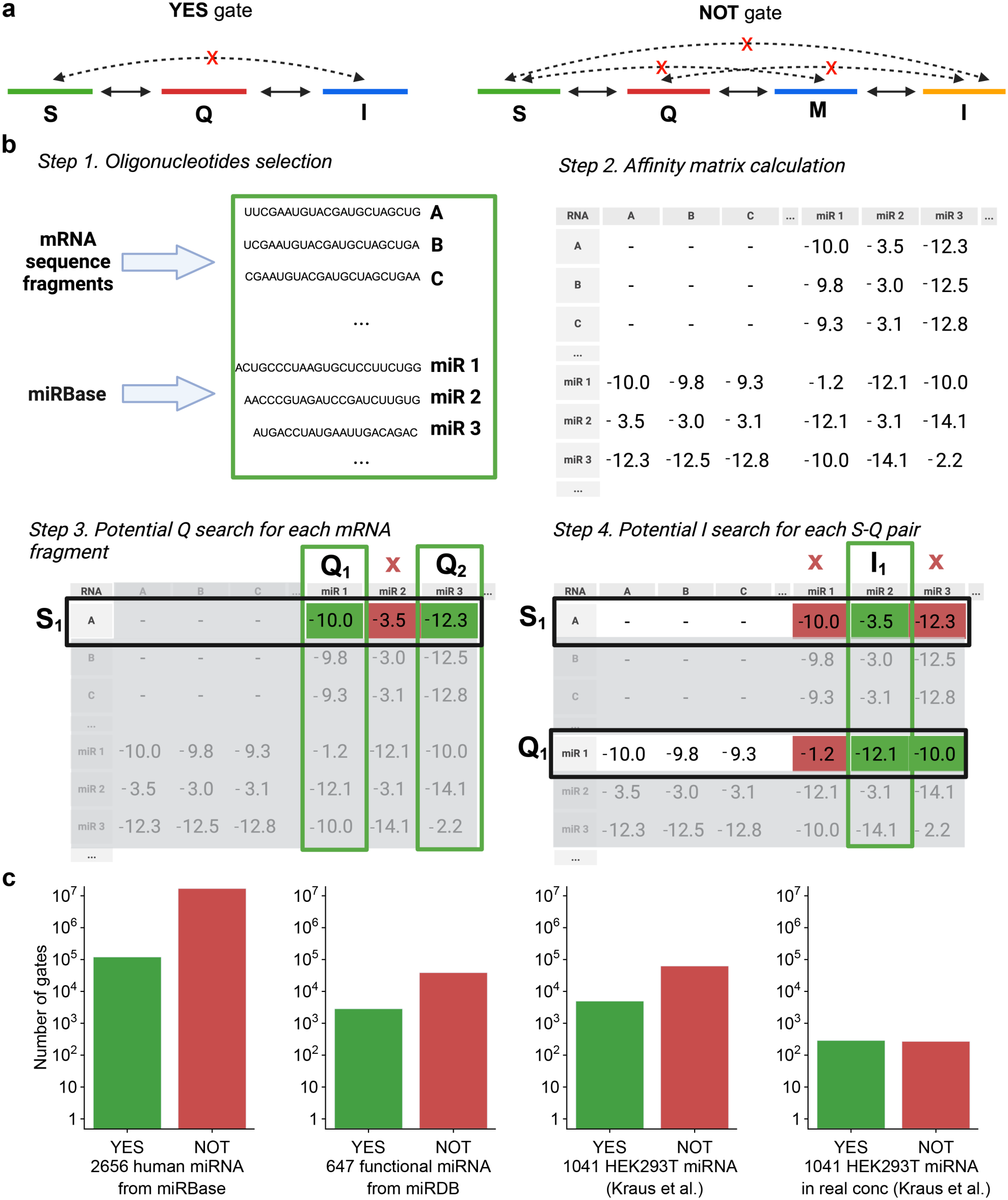
Pipeline for identifying miRNA-based logic gates: **a)** schematic diagram of the YES-gate and NOT-gate: interacting oligonucleotides (i.e., those with sufficiently high affinity) are indicated by arrows; the absence of interaction is indicated by a dashed line crossed out; **b)** a computational pipeline for identifying a potential YES gate where S is an mRNA fragment, and Q, I are miRNAs. The matrix lists the common logarithms of dissociation constants. The values are illustrative; **c)** number of YES and NOT gates identified using different miRNA sets: 2656 annotated human miRNAs from miRBase; 647 miRNAs from miRBase described as functionally significant in miRDB; 1041 miRNAs and isomiRs found in HEK293T cells according to Kraus et al.^47^; number of gates accounting for the concentrations of the participating molecules

We find that these simple YES and NOT logic elements are abundant in the miRBase miRNA network. To identify them, we developed the computational pipeline schematically illustrated in Fig. 1b. First, we scan a selected mRNA using a 22-nucleotide sliding window with a one-nucleotide step and calculate a pairwise affinity matrix for all miRNA–miRNA and miRNA–mRNA fragment interactions using NUPACK. In this section, we use mRNA YLPM1, moderately expressed in HEK293T cells, with approximately 60 copies per cell^47^.

Using this matrix, we identify triads comprising an mRNA fragment (S) and two miRNAs (Q and I), such that the S–Q and Q–I interactions are sufficiently strong, i.e. Kd is below a predefined threshold, which we denote by Ktarg, whereas the S–I interaction is weak, i.e., Kd is higher than a predefined threshold, denoted by Koff. These triads represent candidate oligonucleotide sets capable of implementing YES gates. Candidate NOT gates are identified through an analogous search using the criteria KMI < Ktarg, KSI > Koff, and KQI > Koff. Even under the relatively stringent thresholds of Ktarg = 10^−11^ M and Koff = 10^−7^ M, the miRBase network contains approximately 120,000 candidate YES gates and 16.9 million candidate NOT gates, with gates differing only in S not considered unique. Fig. S1 shows how the numbers of identified YES and NOT gates depend on these thresholds. As the criteria become more stringent, either by decreasing Ktarg or increasing the Koff/Ktarg ratio, the number of candidate gates declines but remains nonzero even at Ktarg values as low as 10^−20^ M or Koff/Ktarg ratios as high as 10^10^.

However, miRBase includes all known human miRNAs, some of which may have limited functional relevance or may not coexist within the same cell type. To confirm if these simple logic elements can be found among more biologically relevant miRNA sets, we repeated the analysis using (1) a subset of 647 miRBase miRNAs annotated as functionally relevant in miRDB^48^ and (2) a dataset of 1,041 miRNAs found in HEK293T cells^47^. Both restricted datasets still contain large numbers of candidate gates, with more than 1,000 YES gates and 10,000 NOT gates identified in each. The number of YES and NOT-gates for different databases is summarized in Fig. 1c. Here and below, we refer to these datasets as the “*functional human miRNA dataset*” and the “*HEK293T miRNA dataset,*” respectively.

A crucial step in assessing the applicability of the obtained data is linking them to actual intracellular miRNA concentrations. It is known that many miRNAs are present in certain cells in extremely low amounts (single copies per cell) and are unlikely to participate significantly in mRNA regulation^49^. We simulated each candidate with input I absent or at its highest estimated concentration across the six HEK293T replicates of Kraus et al.^47^, keeping the total concentrations of the other RNAs at their respective means. We retained candidates if the equilibrium concentration of free S in the expected True state (input 1 for YES and input 0 for NOT) was more than twice that in the False state.

For the selected YLPM1 mRNA, 287 and 269 miRNA sets functioning as YES and NOT gates respectively can be identified (Fig. 1c, last chart). For mRNAs with significantly higher cellular concentrations (500 or more copies per cell), the number of suitable miRNA sets is noticeably smaller due to a reduced number of miRNAs present at comparable concentrations. However, even for some mRNAs with very high transcription levels (e.g. EEF1A1 mRNA with ∼6000 copies per cell and MIF with ∼2600 copies per cell^47^), such sets can still be found with less stringent Kd constraints (Fig. S2).

Finally, we experimentally validated representative YES and NOT gates by synthesizing the selected miRNAs and mRNA fragments (Fig. 2a-b). To measure the output (the concentration of S not bound to Q), we used the previously described methodology, labeling S with a Cy5 fluorophore and Q with a BHQ2 quencher, so that only S not bound to Q produced a fluorescence signal^5^. For the YES gate at 0.5 nM S, the True/False ratio reached 2.5 (even exceeding the theoretical value); for the NOT gate at 1 nM S, it was 1.74 (with an equilibration time of 10-20 minutes). YES gate operation for the other oligonucleotides was shown even for 50 pM S (Fig. S3), which lies near the limit of the instrument’s sensitivity.

**Figure 2.**
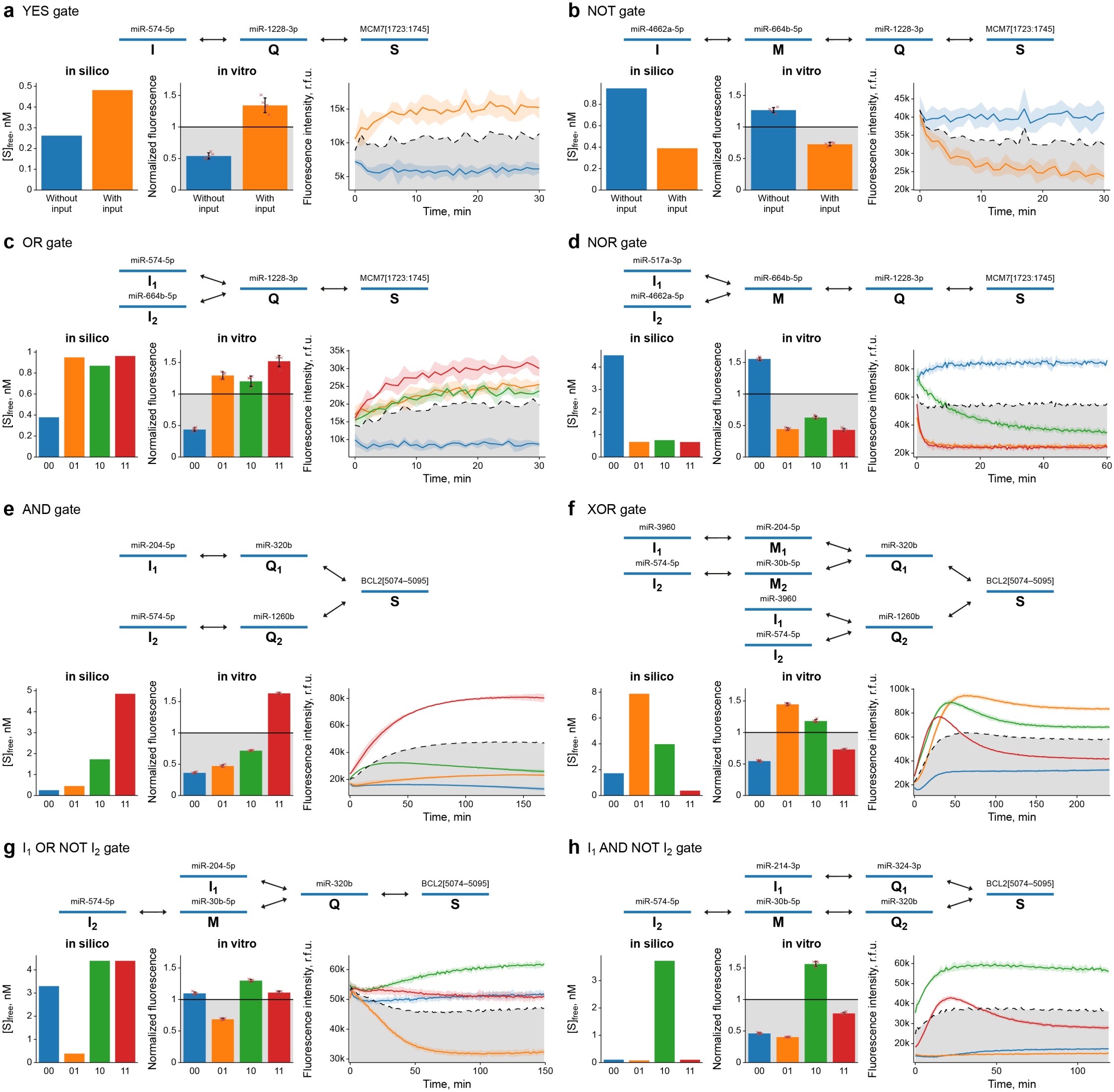
Experimental performance of the miRNA/mRNA-based logic gates. For each gate, the oligonucleotide interaction scheme, the equilibrium concentration of S (nM) calculated by NUPACK (*in silico*), the experimentally measured fluorescence values of Cy5-labeled S (*in vitro*) and the signal change over time (the line represents the mean r.f.u., and the shaded area indicates the 95% CI for n=5 experimental replicates) are shown. The final output of the gate is shown at 30 minutes for YES, NOT, and OR, at 60 minutes for NOR and AND gates, at 90 minutes for I1 OR NOT I2 and I1 AND NOT I2 gates, and at 180 minutes for XOR gate after the start of the measurement. The True/False threshold was determined as an average of the maximum and minimum experimental outputs at each timepoint. The outputs of each gate are normalized by the respective threshold signal. Data are shown in relative fluorescence units (r.f.u.) as mean ± s.d., n = 5 independent samples.

Before identifying a functionally complete set of Boolean functions, we sought to experimentally demonstrate a range of more complex logic gates. Within the functional human miRNA dataset, we identified sets of miRNAs implementing OR, NOR, AND, XOR, I1 OR NOT I2, and I1 AND NOT I2 gates. Their experimental performance is shown in Fig. 2c–h alongside the corresponding NUPACK simulations. Although the simulated and experimentally measured output levels differ quantitatively in some cases, the results are qualitatively consistent, with clear separation between the True and False output states for all experimental gates. Notably, the systems exhibited relatively complex interaction kinetics. Not only did the characteristic equilibration times vary substantially among the investigated miRNA sets, ranging from several minutes to several hours, but the temporal response profiles also differed, with non-monotonic changes in fluorescence observed in more complex systems. For example, the XOR gate initially exhibited a rapid increase in fluorescence for input combinations 01, 10, and 11, followed by a gradual decrease, most pronounced for the 11 combination. Thus, under kinetic control, the system initially operated as an OR gate (Fig. S4), whereas under thermodynamic control, after several hours, it operated as the originally intended XOR gate (Fig. 2f).

### 3.2. Complete set of miRNA Boolean functions and miRNA square-root calculator

Beyond implementing individual logic gates, a key test of molecular programmability is whether the computational function can be changed without redesigning the input and output interfaces. Such interface-preserving reconfiguration would allow the same molecular signals to be processed according to different logical rules while retaining a common readout, distinguishing a versatile computing platform from a collection of independently designed circuits. We previously demonstrated such programmability in systems based on molecular commutation by implementing different continuous functions while keeping the input and output molecules fixed^5^. Here, we asked whether similar programmability could be achieved using a limited repertoire of miRNAs with fixed sequences. Two binary inputs, I1 and I2, define 16 possible single-output Boolean functions, ranging from the trivial constant functions to XOR and XNOR. We therefore tested whether all 16 functions could be implemented while keeping the input oligonucleotides I1 and I2 and the output oligonucleotide S fixed. In this section, we used a dataset of functional human miRNAs, with fragments of FTL mRNA as outputs.

We first applied the screening procedure described above to identify all candidate XOR and XNOR implementations (Fig. 3a), choosing these gates because they require the largest number of oligonucleotides. We then paired XOR and XNOR implementations that shared the same input oligonucleotides, I1 and I2, and output oligonucleotide, S. As shown in Fig. S5, the combined oligonucleotide repertoire of each matched XOR/XNOR pair was sufficient to implement 15 of the 16 possible logic gates. Implementing the remaining NOR gate required only one additional oligonucleotide M5, that interacts with Q1, I1 and I2. To find it, we performed final screening for each XOR/XNOR pair.

**Figure 3.**
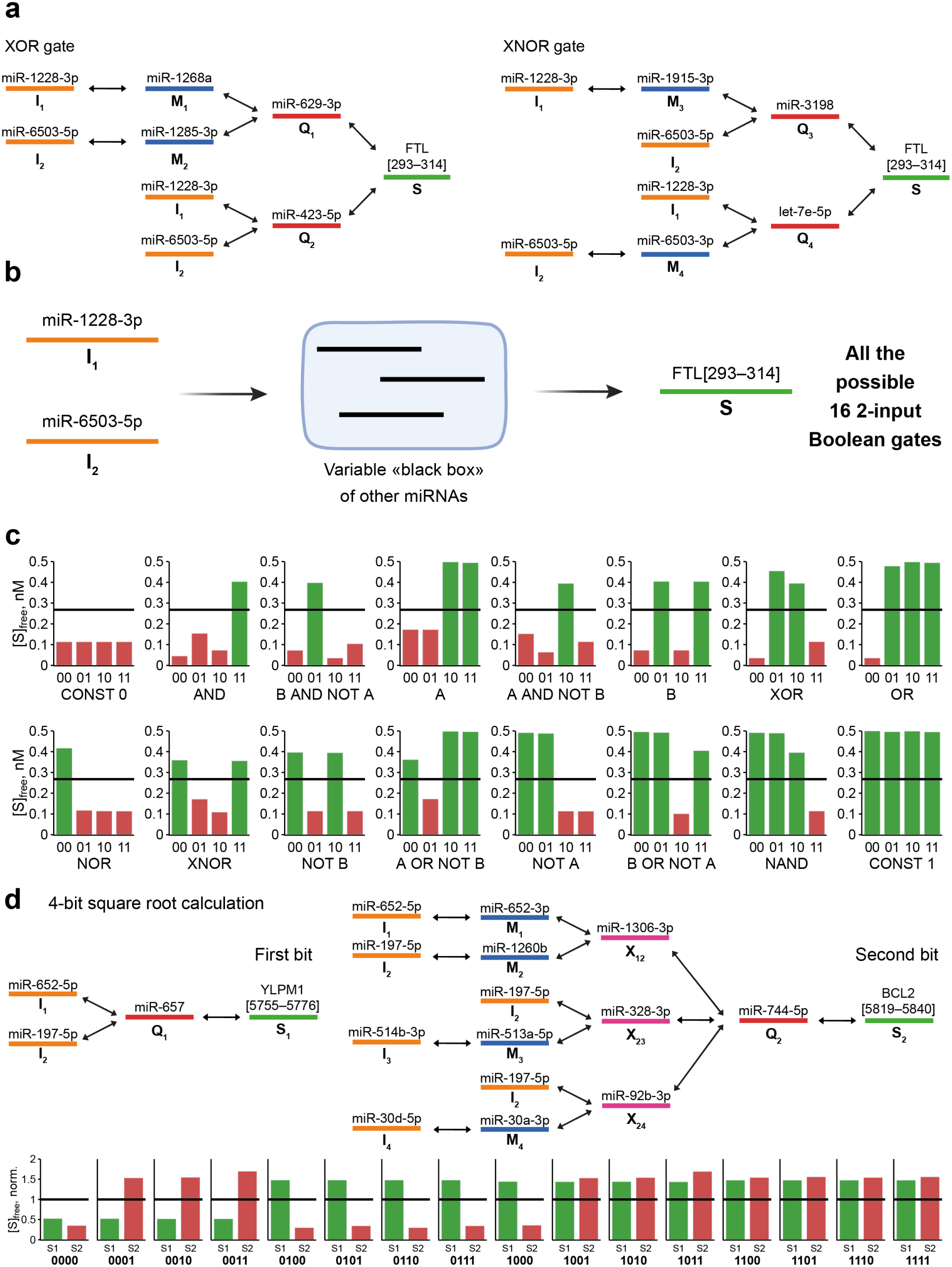
Complete set of miRNA Boolean functions and miRNA square-root calculator: a) schemes of XOR and XNOR gates (showing the general diagram and specific gate implementations used below); **b)** general scheme of a two-input logic gate; **c)** *in silico* performance of all 16 logic gates for inputs I1 (hsa-miR-1228-3p) and I2 (hsa-miR-6503-5p); **d)** circuit scheme and *in silico* performance of the 4-bit square root calculation.

Using this approach, we successfully identified such a miRNA/mRNA set, implementing all 16 Boolean single-output two-input functions with fixed input miRNAs (miR-1228-3p and miR-6503-5p) and output mRNA fragment (Fig. 3b); NUPACK-simulated performance of these logic gates is shown in Fig. 3c. The result supports an important hypothesis – the effect of a given miRNA (input) on a certain mRNA (output) can be entirely determined by the presence of other miRNAs in the system. We also repeated the NUPACK simulations allowing complexes of up to three strands and found that the predicted circuit outputs remained nearly unchanged (Fig. S6).

To demonstrate more complex computation, we chose a recognized benchmark in molecular computing: calculating the square root of a four-bit binary number. Qian and Winfree implemented this benchmark using a strand-displacement circuit comprising 130 distinct DNA strands, with computation taking approximately 10 h^50^. Song et al. subsequently developed a polymerase-driven circuit requiring 37 distinct DNA strands, with a maximum half-completion time of approximately 25 min^51^. In our previous work, we implemented the same operation through molecular commutation using only 9 processing strands, 4 input strands and 2 fluorescent signal strands, with less than 5 min of computation^5^. The oligonucleotide interaction scheme for this circuit is shown in Fig. 3d. Using the miRNA search algorithm described in the previous sections, we identified a suitable miRNA–mRNA set, implementing this computation scheme, and further optimized the concentrations of its components. NUPACK simulations of the optimized miRNA square-root calculator (Fig. 3d) show correct operation for all 16 possible input combinations and robust separation between the True and False states of both outputs.

The demonstrated Boolean and square-root computations provide striking examples of the computational power of endogenous miRNA networks, while also revealing a broader principle: endogenous miRNA repertoires contain networks capable of implementing complex, arbitrarily specified input-output mappings. Because these particular functions are unlikely to have been directly selected by evolution, our ability to identify them points to a substantial latent information-processing capacity of miRNA networks.

### 3.3. Programmable continuous responses of miRNA networks

The logic gates examined above show that miRNAs can form networks that activate or deactivate a target gene in response to predefined combinations of input signals. However, miRNA levels in real biological systems are more likely to vary continuously than to switch strictly between absence and presence. Our previous work showed that complex continuous input–output dependencies (including algebraic functions such as y = sin(x)) can be achieved in oligonucleotide networks by artificially designing all network components^5^, but whether comparable behavior can be realized using only endogenous molecules remained unclear. In this section, we show that continuous variation in the concentration of a single miRNA can generate complex nonlinear predefined response profiles in the free mRNA level.

However, in contrast to the logic gates, it is generally difficult to anticipate a particular desired miRNA network topology for a given y(x) function. We therefore adopted an alternative graph-based search strategy. The functional human miRNA set was represented as a graph in which nodes correspond to miRNAs and edges connect pairs with dissociation constants below a specified Kd threshold (Fig. 4a). The resulting graph is highly interconnected: as shown in Fig. 4b, the mean percentage of miRNAs reachable from a given miRNA within four steps (here termed 4-step reachability) depends on the Kd threshold and remains approximately 50% even at the stringent cutoff of Kd = 4*10^−11^ M.

**Figure 4.**
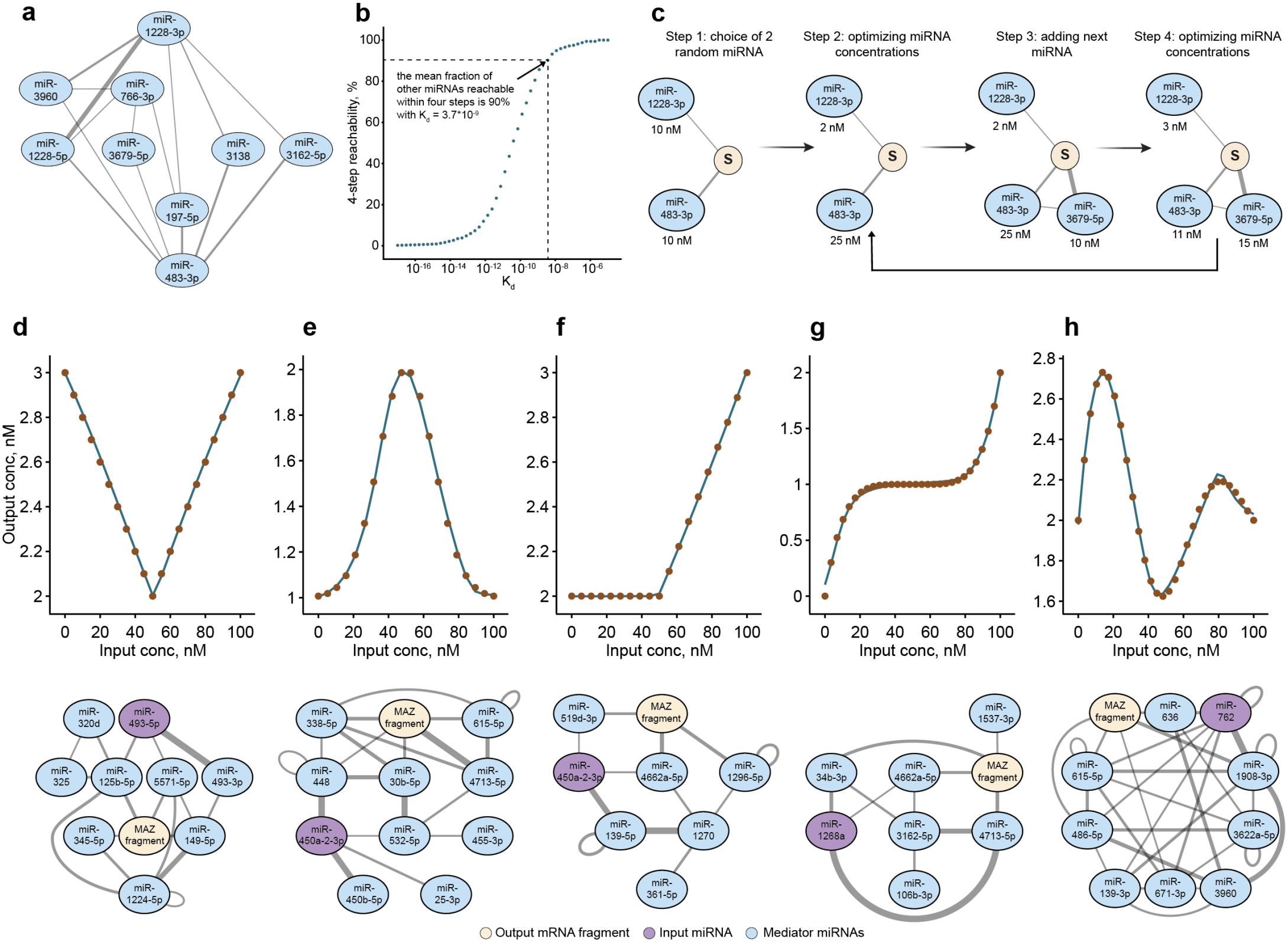
Continuous response functions realized with a miRNA network: **a)** a fragment of the miRNA interaction network at 37°C. Edges are drawn between miRNAs whose K_d_ is below the threshold of 10^-12^ M as calculated with NUPACK; the edge thickness is linearly correlated with the interaction energy; **b)** the dependence of the graph connectivity parameter (averaged over all vertices, the fraction of vertices located at a distance of no more than 4 from a given one) on the specified K_d_ threshold; **c)** evolutionary search pipeline for oligonucleotide selection to achieve specified response patterns; **d-h)** NUPACK simulations of miRNA–mRNA networks designed to reproduce absolute-value (d), Gaussian (e), rectified linear (f), fifth-power (g), and damped sinusoidal (h) responses, as defined in Section 6.8. The horizontal axis shows the total input miRNA concentration C_I_, and the vertical axis shows the equilibrium concentration of the free MAZ mRNA fragment [S]_free_, both in nM. Brown dots show the target output concentrations obtained by adding the reference concentration S_0_ to each target function, and blue lines show the NUPACK predictions. Below each plot, the set of miRNAs used is shown as a network graph, where the interaction energy is linearly correlated with edge thickness; only interactions with a K_d_ < 10^-7^ M are shown.

As an initial solution, we randomly selected a connected three-node subgraph comprising the MAZ mRNA fragment as the output and two miRNAs, one of which was designated as the input. We then optimized the concentrations of all non-input components to minimize the deviation between the target function, y(x), and the NUPACK-predicted value. The subgraph was subsequently mutated by adding a randomly selected miRNA. After each mutation, component concentrations were reoptimized, and the best-performing subgraphs were retained for the next iteration. This procedure was repeated until the deviation from the target function fell below a predefined threshold.

To illustrate the range of achievable behaviors, we selected five representative target input–output functions: (1) a sharp minimum (y∼|x|) or (2) a smooth maximum (y∼Gauss(x)) at a specific input concentration; (3) activation above a given threshold, y ∼ ReLU (x - x_0_), (4) two phases of rapid growth separated by a broad flat plateau, y ∼ x^5^, (5) damped oscillations, y ∼ sin(x)*e^-x^. Here, x denotes the scaled total concentration of the input miRNA, and y denotes the equilibrium concentration of the output mRNA fragment relative to an arbitrarily chosen baseline of 1 nM or 2 nM. Using the optimization procedure described above, we identified miRNA–mRNA networks closely approximating each target response profile (Figs. 4d-h).

We note that in the classical model, an increase in miRNA concentration should monotonically decrease the free mRNA concentration. Some deviations from this simple behavior were reported: competition for a shared miRNA can sharpen threshold-like target repression^52^, and models of reciprocal miRNA–mRNA regulation predict bistability^53^. However, our results suggest that miRNA networks may provide cells with a natural mechanism for creating input–output responses of virtually any needed functional form, potentially representing an important modality of miRNA-mediated regulation.

### 3.4. miRNA ensembles for neural-network-like computations

Logic gates and continuous response functions can serve as elementary computational building blocks that can be rationally combined into cascades to implement more complex operations, as in our digital square-root circuit. By contrast, computation in many advanced systems—both natural, such as the brain, and artificial, such as neural networks—cannot be readily reduced to a set of interpretable signal-processing pathways.

In this section we demonstrate that the complex interactions inherent to miRNA networks can naturally support this kind of distributed, neural-network-like information processing. As an illustration, we consider a toy problem: constructing an “RNA sommelier”, a miRNA network that identifies a wine’s grape cultivar from its physicochemical properties encoded as miRNA concentrations. We use a standard wine-recognition benchmark dataset of 178 samples of three cultivars, each characterized by 13 physicochemical measurements such as alcohol content, flavonoid concentration and hue.

The 13 property values are linearly mapped onto the 0–10 nM range and encoded as the concentrations of 13 corresponding input miRNAs. The network output is represented by equilibrium free concentrations of three output oligonucleotides that are fragments of three distinct mRNAs (FDPS, CCT8 and MAZ), with each output assigned to one cultivar. The predicted cultivar is determined using a winner-take-all rule, i.e., the output with the highest equilibrium concentration is selected. To maintain biological plausibility, we also restrict all network miRNAs to those co-expressed in HEK293T cells, making it more plausible that the selected components could coexist within a single cell. The complete workflow, from input encoding through network computation to output decoding, is summarized in Fig. 5a.

**Figure 5.**
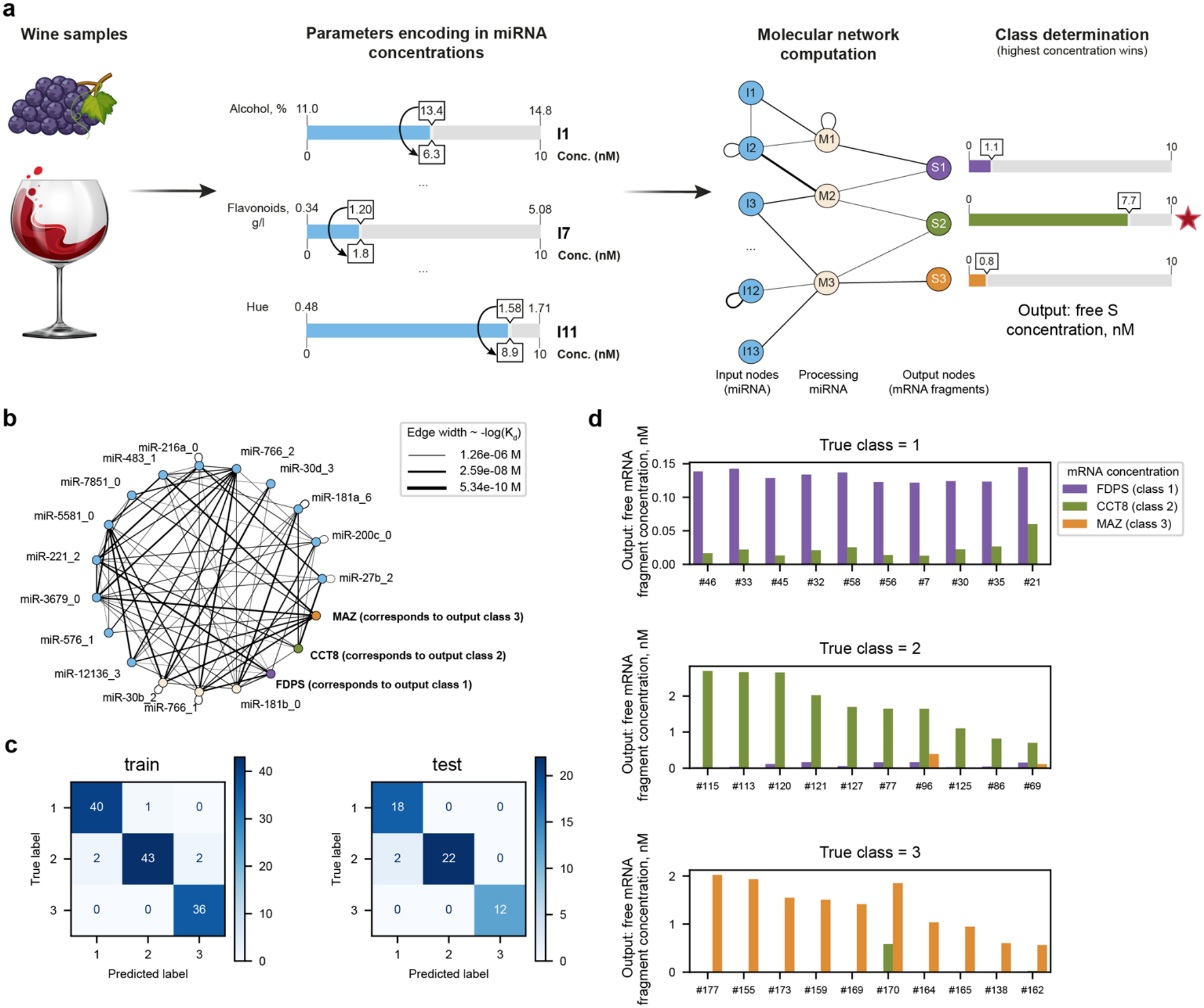
miRNA-based molecular network: **a)** Pipeline for the wine classification machine learning task using a molecular miRNA network (numerical values are illustrative); **b)** composition of the optimized network (the interaction strength between components is indicated by the graph edge thickness); **c)** confusion matrices for the train and test datasets; **d)** output concentration values for the 10 best-performing samples of each class in the test dataset.

To identify such a miRNA network, we used the same evolutionary search with concentration optimization approach, described in the previous section, with standard classification cross-entropy loss as the objective function. The trained network demonstrates an exceptionally high accuracy of 96.0% on the training set and 96.3% on the test set; confusion matrices are shown in Fig. 5c. Moreover, the correctly classified samples show robust separation between the signal corresponding to the correct output and those corresponding to the two incorrect outputs, as shown in Fig. 5d for the 10 best-performing samples from each class. Remarkably, beyond the 13 input miRNAs and 3 output mRNA fragments, the network requires only 3 additional processing miRNAs to operate correctly; the interaction graph of the resulting network is shown in Fig. 5b. This compact architecture likely stems from the high overall connectivity of the HEK293T miRNA network and highlights the potential of miRNA networks to tackle even more challenging data-processing tasks.

The capabilities demonstrated allow us to hypothesize that miRNAs may do more than mediate individual regulatory effects: acting collectively, they could form a reasoning and decision-making system of a cell, that translates incoming information into complex phenotypic responses in ways that cannot be inferred from individual miRNA–target interactions or other well-defined pathways alone.

### 3.5. Natural miRNA sequences are particularly well suited to molecular computation

The ability to implement diverse and complex computations using endogenous miRNAs raises a question: is this computational capacity a generic property of any random RNA network, or is it enabled by the specific sequences of natural miRNAs? This question is particularly relevant in light of a recent study^24^, which suggests that networks of abstract molecules with randomly assigned interaction affinities can perform various molecular commutation-based computations. To address this question, we compared the natural miRNA network with networks of randomly generated and sequence-shuffled RNAs of the same size (see Supplementary Note 2 for a detailed analysis).

The natural miRNA network differs from random RNA networks in both the distribution of interaction affinities and network topology: the natural network contains several times as many strong interactions as the random networks (Fig. S7) and is substantially closer to a bipartite graph (Fig. S9) when compared under identical conditions. These differences are accompanied by a greater computational capacity of the natural miRNA network, in which we identified more candidate logic gates than in any of the random RNA libraries (Fig. S11). This distinction becomes particularly apparent for more complex computations. Using identical search and validation criteria, we identified 113 oligonucleotide sets capable of implementing all 16 two-input Boolean functions with fixed input and output molecules in the natural miRNA library, but none across the ten random-sequence libraries (Fig. S12).

Together, these results suggest that, although computational capacity is not unique to natural miRNA networks, naturally occurring miRNA sequences provide a particularly favorable substrate for molecular computation. This highlights the hypothesis that natural selection acting on individual miRNA sequences may have shaped the collective information-processing properties of the network, even if these properties were not themselves direct targets of selection.

## 4. Discussion

### 4.1. Molecular commutation as a framework for understanding miRNA interactions

MicroRNAs are extensively studied molecules, with a wealth of specific and well-characterized examples of their function, underscored by the 2024 Nobel Prize. Argonaute (Ago)–bound miRNAs repress target mRNAs by promoting mRNA decay or inhibiting translation^54^. The competing endogenous RNA (ceRNA) hypothesis further proposes that transcripts can influence one another’s regulation by competing for shared miRNAs^30–34^. Much less is understood about direct miRNA-miRNA interactions. This limited focus can be attributed to the prevailing model of miRNA action, which assumes that miRNAs are primarily bound to Ago proteins and act by “scanning” mRNAs^54^. Nevertheless, there are proofs that the pool of Ago-unbound miRNAs is not as negligible as once thought^41^. Moreover, several studies have confirmed the existence of miRNA-miRNA duplexes in living cells^28^ and demonstrated the potential functional consequences of such interactions^39^.

However, miRNA-miRNA interactions have never been the subject of large-scale research and were largely considered rare phenomena of uncertain significance. Molecular commutation provides a framework for understanding how such interactions can affect the wider RNA network. This phenomenon should occur in virtually any molecular network whose components interact reversibly with one another, but nucleic acids are particularly well suited to this mechanism: their small four-letter alphabet and Watson-Crick base pairing give rise to a vast number of potential interactions within RNA and DNA networks, and the human miRNA repertoire investigated here is no exception. We have previously demonstrated that weak-affinity interactions in engineered systems, resulting from partial complementarity, can lead to complex interference effects, enable the design of sophisticated logic gates; “maximally non-complementary” oligonucleotides were even shown to influence protein expression levels in a cell-free expression system by interacting with intermediate molecules rather than the corresponding mRNA^5^. In this paper, we show that even a limited repertoire of miRNAs can form a network rich enough in interactions to support computations of increasing complexity.

### 4.2. Limitations of the study

It is essential to acknowledge the limitations of the approach used in this study. First, most of our reasoning and conclusions directly rely on data from NUPACK calculations. While this and previous works in molecular commutation would be much less comprehensive without this algorithm, it can, in some cases, introduce inaccuracies^5,6^. Second, our model does not account for the binding of miRNAs to Argonaute proteins but rather relies on the assumption that a certain fraction of free miRNAs is present in the cell. This undoubtedly affects binding thermodynamics, since Argonaute loading can alter the affinity and binding kinetics of miRNA guides and favor seed-mediated target recognition^54,55^. Third, the current model includes only miRNAs and up to three target mRNAs, omitting interactions with other oligonucleotides in the cell. Fourth, in our search for logic gates, we did not consider the secondary structure of mRNA and the accessibility of binding sites. Finally, our estimates of intracellular oligonucleotide concentrations were based on sequencing data, which are inherently subject to technical noise and detection biases. Nevertheless, even a limited mRNA screen yielded numerous candidate interaction motifs. This suggests that related effects on mRNA availability could arise through different RNA combinations as binding affinities and concentrations vary.

### 4.3. Future directions

A critical practical question arising from the study of such networks is how to investigate them experimentally. It would seem to require, at a minimum, knowledge of all oligonucleotide sequences and their concentrations within a cell, as well as the ability to accurately calculate all interaction constants. Achieving such precision remains formidably challenging: for instance, small RNA sequencing methods are not free from biases, particularly in the quantitative assessment of all such RNAs. Small-RNA quantification can be improved through two complementary approaches: refining conventional workflows that sequence cDNA copies of RNA, and developing methods that read native RNA molecules directly. The first approach targets biases introduced during adapter ligation and amplification and uses RNA standards to calibrate abundance estimates, as exemplified by 4NBoost^56^. The second avoids PCR amplification but requires specialized protocols to capture and read short mature miRNAs in full, as exemplified by nanopore-based Direct-miR-seq^57^. Both approaches require stringent control of genomic DNA contamination during sample preparation. However, the accumulation of measurement uncertainties and binding affinity prediction inaccuracies would inevitably lead to deviations of real system behavior from predictions, making precise quantitative modeling difficult.

What, then, is the path forward? We currently posit that the study of the cellular **affinome** – the totality and strength of oligonucleotide interactions within a cell – should be based on direct measurements of these interactions in the actual cellular environment. Current sequencing methods, while powerful, were originally designed for other purposes and may be insufficiently sensitive to capture the dynamics of weak-affinity networks. Alternatively, direct measurements of the influence of the cellular cytoplasm on oligonucleotide interactions (which can be conducted, for example, using established techniques involving fluorophore- and quencher-labeled oligonucleotides) can provide profound insights into the overall strength and significance of this influence and can also assess its impact on specific therapeutic oligonucleotides.

Interaction kinetics may provide an additional layer of computation. We showed that the same oligonucleotide system can produce different logical outputs depending on when it is read, functioning as an OR gate in the early “kinetic” regime and as an XOR gate in the later “equilibrium” regime (Fig. S4). Previous studies have characterized and modeled hybridization kinetics for long complementary regions^58^, duplexes containing mismatches^59^, and short oligonucleotides^60^. However, predictive models for the dynamics of mixtures of partially complementary oligonucleotides remain far less developed than models for their equilibrium behavior. Further research and the development of predictive tools could clarify what oligonucleotide networks can compute over time, much as NUPACK has helped us explore what they can compute at equilibrium.

### 4.4. Random networks and natural selection

Perhaps the most fundamental question underlying this research is whether weak-affinity interactions are merely insignificant noise, or whether nature has learned to harness them for specific functions. In contrast to traditional high-affinity pathways, weak interactions may be numerous even in completely random molecular networks, potentially enabling these networks with computational capabilities. However, the natural miRNA network is not expected to be entirely random – it has been subject to the pressure of natural selection, that operates on the net outcome of all molecular interactions. Therefore, if a network of miRNAs or other small RNAs interacts with oligonucleotides that are important to the cell and significantly alters their mutual interactions, this interference should influence the evolutionary selection of their sequences, and the only question is how strongly and in precisely what way this influence happens. At least three evolutionary scenarios can therefore be considered: (1) selection may suppress low-affinity interactions that interfere with biological function; (2) such interactions may persist as largely neutral consequences of selection on other sequence properties; or (3) selection may favor interactions that contribute to beneficial regulatory responses. Consistent with the latter two hypotheses, we showed that the natural miRNA network differs substantially from random networks in both the number of strong interactions and its topology, enabling it to perform more complex computations. This finding alone leaves open whether selection has acted specifically on the network’s computational functions, and it calls for further investigation of this possibility.

### 4.5. Outlook

Thus, this work characterizes a complex, previously overlooked interaction network among human miRNAs. We have shown for the first time the feasibility of creating biocomputing circuits based solely on natural oligonucleotides using molecular commutation phenomena. Furthermore, we have shown how the properties of this network can be harnessed to generate sophisticated response patterns. We believe that the further investigation of interactions between various RNA species (either miRNAs or many others) through the lens of molecular commutation, particularly under conditions that closely mimic the cellular environment, represents a critical step towards a comprehensive understanding of the functioning of living nature, which is fundamentally based on nucleic acid molecules.

## 5. Materials and methods: experimental section

### 5.1. Materials

RNA oligonucleotides were purchased from Genterra (Russia), all of them were purified by polyacrylamide gel electrophoresis (PAGE). A full list of the used oligonucleotides and their properties is provided in Supplementary note 1.

The following chemicals were purchased and used without further purification: tris(hydroxymethyl)aminomethane (Paneco LLC, Russia), tris(hydroxymethyl)aminomethane hydrochloride (Diaem LLC, Russia), sodium chloride (Helicon LLC, Russia), Tween 20 (AppliChem Panreac, Spain). RiOs-DI 3 water (Merck Millipore, Burlington, MA, USA) was used for the preparation of aqueous solutions.

### 5.2. In vitro logic gates performance

Fluorescence measurements were carried out in black 384-well or 96-well plates (SPL) using a Clariostar spectrophotometer (BMG Labtech, Ortenberg, Germany). Excitation and emission wavelengths were set to 610 nm (bandwidth 30 nm) and 675 nm (bandwidth 50 nm), respectively. All measurements were performed at 37 ^°^C.

Logic-gate experiments were conducted in 0.1 M Tris buffer, pH 7.4, with 0.1 M NaCl, 3 mM MgCl_2_ and 0.01% Tween 20 (TBST buffer). Generally, investigation of logic-gate performance was performed by mixing 50 µl of 2× concentrations of non-input oligonucleotides with 50 µl of 2× concentrations of the input oligonucleotides. Before fluorescence measurements, these mixtures were separately preincubated at 37 °C for at least 30 min. They were then combined using a multichannel pipette, with a delay of 1–5 min between mixing and the start of measurements. Fluorescence kinetics were recorded at 37 °C without shaking, with measurements taken every minute. Experiments lasting longer than 1.5 h were performed in 96-well plates sealed with a protective film to prevent evaporation; shorter experiments were performed in unsealed 384-well plates. No background subtraction was performed.

### 5.3. Statistical analysis

All experimental studies were evaluated with n = 5 independent samples at each data point to ensure reproducibility. Sample sizes are noted in the figure legends. No statistical methods were used to predetermine sample size. No specific blinding or randomization method was used. Data are presented as individual measurements as well as means ± s.d.

## 6. Materials and methods: computational section

### 6.1. miRNA and mRNA data

All mRNA sequences used in this study, namely the mRNA sequences encoding the proteins YLPM1, BCL2, FDPS, CCT8, MAZ, MCM7, MIF, EEF1A1, FTL, EEF1B2, COX8A, PRDX1 and CCNG1 were obtained from the UCSC Genome Browser^61^.

Throughout this work, we use two miRNA datasets unless otherwise specified:

1. “Functional human miRNA dataset”: mature Homo sapiens miRNAs from miRBase^43^ that are annotated as functionally relevant in miRDB^48^.
2. “HEK293T miRNA dataset”: a miRNA dataset derived from HEK293T cells sequencing data^47^. From Supplementary Table S5 of Kraus et al.^47^, we retained 1,041 miRNA and isomiR entries with nonzero abundance in at least one of the six HEK293T replicates after rounding copies per 10 pg of total RNA to the nearest integer.

For the concentration-based screens in Fig. 1c and Supplementary Fig. S2, we estimated miRNA and mRNA concentrations from data reported by Kraus et al.^47^. For each miRNA, we used the abundance reported for six HEK293T replicates. We converted copies per 10 pg of total RNA to copies per cell by multiplying each value by the corresponding replicate’s total RNA mass per cell and dividing by 10 pg. The replicate-specific RNA masses ranged from 30.00 to 58.72 pg per cell.

For the YLPM1, EEF1A1, and MIF transcripts, we used 44 transcripts-per-million (TPM) values per transcript. We assumed a total abundance of 10^6^ mRNA molecules per cell, so each TPM unit corresponded to one estimated copy per cell. We converted the estimated copy numbers for both miRNAs and mRNAs to molar concentrations by dividing by Avogadro’s constant and an assumed cytoplasmic volume of 1 pL per cell^62^. For each RNA, we calculated the arithmetic mean and standard deviation across its measurements, using six values for each miRNA and 44 for each mRNA.

### 6.2. NUPACK predictions

The NUPACK package for the Python programming language (version 4.1.0.1) was employed in this study. Unless stated otherwise, the following nupack.Model parameters were used: material = ‘rna06’, ensemble = ‘stacking’, celsius = 37 °C, sodium = 1.0 M, and magnesium = 0.0 (the only value supported by NUPACK RNA06 model). The equilibrium constants were computed according to Dirks et al.^44^:

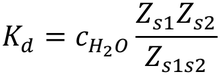

where the indices s1 and s2 refer to the interacting oligonucleotides, Z denotes the partition function of the respective complex, and c_H2O_ is the molar concentration of water. The partition function was computed as the pfunc attribute of the nupack.complex_analysis object. Unless otherwise specified, the max_size parameter was set to 2.

The final simulations of all the identified systems were performed entirely in NUPACK, including the calculation of equilibrium concentrations using nupack.complex_concentrations.

### 6.3. Gradient concentrations optimization

At the intermediate stages, particularly during optimization, equilibrium concentrations were computed using the iterative method reported by van Dorp et al.^63^ to accelerate the calculations. Briefly, the equilibrium concentrations (x_i_) were updated iteratively according to the following fixed-point map:

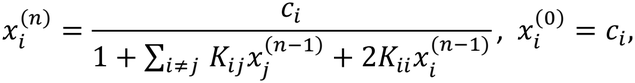

where c_i_ denotes the total concentrations, K_ij_ denotes the association constants, n denotes the current iteration. During concentration optimization for the continuous-response networks (Fig. 4) and the Wine classifier (Fig. 5), the fixed-point equilibrium solver was run for 500 iterations per equilibrium calculation. To ensure correct calculation of equilibrium concentrations with this method in systems involving homodimerization, the K_ii_ constants were multiplied by two.

Given the selected miRNAs (and therefore their affinity matrix) and the chosen objective function, an additional optimization of miRNA concentrations was performed in some cases to further minimize the objective. In these cases, equilibrium concentrations were calculated using the van Dorp method with a fixed number of iterations. Because both this calculation and the objective function, which is defined below for each individual study, are explicit differentiable expressions, we used the automatic differentiation tools provided by JAX to enable gradient-based optimization^64^.

For the studies shown in Figures 4c-h and 5, the Adam optimizer with a cosine learning rate schedule was used (initial learning rate = 1, final learning rate = 10^-5^; 1000 steps for Figure 4c-h and 100 steps for Figure 5). Concentrations in nM were directly optimized to minimize the selected objective function. At each optimization step, concentrations were manually clipped to the user-defined c_min_ and c_max_ range.

We note that, for the studies presented in this work, both optimization methods can be used interchangeably without significantly affecting optimization performance.

### 6.4. General pipeline for miRNA logic gates identification

The following computational pipeline was applied for logic gates search:

1. **mRNA Fragmentation:** The target mRNA was segmented into 22-nucleotide fragments, corresponding to the average length of a miRNA.
2. **Binding Affinities Calculation:** The dissociation constants (K_d_) for miRNA-miRNA, miRNA-mRNA fragment and mRNA fragment-mRNA fragment complexes were computed using NUPACK.
3. **Thresholds Setting:** A threshold for target interactions, K_targ_, was set (i.e., an interaction is considered significant if its K_d_ < K_targ_), along with a threshold for off-target interactions, K_off_ (i.e., an off-target interaction is considered sufficiently weak if its K_d_ > K_off_).
4. **Target Pairs Identification:** For each mRNA fragment, denoted as S, a corresponding target miRNA Q was identified with K_SQ_ < K_targ_.
5. **YES Gates Search:** For each identified pair (S, Q), a search was conducted for all miRNAs I satisfying the conditions K_QI_ < K_targ_ and K_SI_ > K_off_. The resulting sets (S, Q, I) were considered potential YES gates.
6. **Complex Gate Assembly:** The search for more complex logic gates proceeded analogously. Subsequent oligonucleotides were iteratively added to the identified sets, with strict adherence to the constraints on their target and off-target interaction constants as dictated by the structure of the respective target logic gate.

### 6.5. Identification of YES and NOT logic gates operating at near-physiological concentrations (Figures 1c and S2)

For this study, HEK293T miRNA dataset was used (see section 6.1), with fragments of the human YLPM1 mRNA serving as the target.

1. We identified candidate gates using the pipeline in Section 6.4. Target interactions required a dissociation constant below 10 pM, and off-target interactions required a dissociation constant above 100 nM.
2. We filtered candidates for compatibility with increasing concentrations along the S–Q–I chain for YES and the S–Q–M–I chain for NOT. Let C_x_ denote mean concentration of molecule x in cells, and σ_x_ denote the standard deviation. We applied the following conditions.

a. For YES gates: C_Q_ + 2σ_Q_ > C_S_ −2σ_S_ and C_I_ + 2σ_I_ > C_Q_ −2σ_Q_.
b. For NOT gates: C_Q_ + 2σ_Q_ > C_S_ −2σ_S_, C_M_ + 2σ_M_ > C_Q_ −2σ_Q_, and C_I_ + 2σ_I_ > C_M_ −2σ_M_.

This step was introduced to gently eliminate potential gates where the concentrations of participating RNAs in HEK293T cells are unsuitable for their function, i.e., where concentrations of participants decrease significantly along the path from S to I.

1. We used the NUPACK 4.1.0.1 RNA model at 37 °C to calculate the equilibrium concentration of free S with complexes of up to two strands. The total concentrations of S, Q and, for NOT, M were set to their respective means. The concentration of I was zero for input state 0 and the highest concentration observed across the six HEK293T replicates for input state 1. A candidate passed when free S in the True state exceeded twice its value in the False state. Each distinct assignment of miRNAs to roles was counted once if any S window met this criterion. For MIF and EEF1A1 we repeated the screen with target cutoffs of 1 nM and an off-target cutoff of 100 nM.

### 6.6. Identification of 16 logic gates with a common output S and inputs I_1_ and I_2_ (Figure 3)

For this study, the functional human miRNA dataset (see section 6.1) was used, with fragments of the human FTL mRNA serving as the target. For an efficient search, we noted that any gate can be derived from XOR or XNOR by removing selected oligonucleotides, with the exception of the NOR gate. The NOR gate requires only one additional oligonucleotide. Thus, the search for all 16 gates can be reduced to identifying XOR and XNOR gate pairs with shared inputs and outputs, followed by the identification of an additional oligonucleotide, M_5_, required to construct the NOR gate. The remaining 13 gates can then be obtained simply by removing appropriate oligonucleotides from one of these three gates. Thus, the following search pipeline was used:

1. Following the general pipeline described in Section 6.4, all possible XOR and XNOR gates (Fig. 3a) were identified with the parameters K_targ_= 3*10^-10^ M and K_off_ = 3*10^-9^ M.
2. XOR and XNOR candidates sharing identical S, I_1_, and I_2_ oligonucleotides were paired. The resulting sets were screened for weak off-target interactions in the two AND NOT gates. 2. The matched sets were further filtered by comparing successive interactions along the relevant chains from S toward the inputs. Each tested dissociation constant had to be less than twice that of the preceding interaction. For example, for the NOT chain S-Q-M-I, K_QM_<2*K_SQ_ and K_MI_ < 2*K_QM_.
3. For each retained set, we searched for an oligonucleotide M_5_ that interacted with Q_1_, I_1_, and I_2_ with K_d_ < K_targ_ and with S with K_d_>K_off_. The same twofold criterion was applied along both NOR interaction chains.
4. For each candidate set, NUPACK was used to calculate the equilibrium concentration of free S for all four input combinations of each of the 16 gates. The total concentrations were 0.5 nM for S, 0.8 nM for each Q, 2.2 nM for each M, and 5 nM for each input when present. Candidate sets were ranked by the ratio of the lowest True output to the highest False output across all 64 states, and the highest-ranked set was chosen. Figure 3c shows free S concentrations in nM and a common threshold defined as the midpoint between the minimum and maximum outputs across all 64 states.

### 6.7. Concentration optimization for square-root computation (Figure 3)

We searched for candidates matching the four-bit square-root circuit topology (Fig. 3d) using the procedure described in Section 6.4, with K_targ_ = 0.15 nM and K_off_ = 15 nM. We screened all 22-nt windows in the YLPM1 and BCL2 transcripts against the library of 647 human miRNAs to identify candidate output strands S_1_ and S_2_, respectively. Furthermore, along each branch of the square-root circuit, successive K_d_ values were required to decrease strictly from the output toward the input. We also required K_d_(I_2_, X_23_) < K_d_(M_3_, X_23_) and K_d_(I_2_, X_24_) < K_d_(M_4_, X_24_).

For each candidate four-bit square-root circuit, we fixed the total concentrations of the two output strands, S_1_ and S_2_, at [S]_0_=0.5 nM each. We optimized the concentrations of the nine processing strands and the four input strands within 10^-3^-10 nM. Each input strand was supplied at its optimized concentration for bit 1 and at zero concentration for bit 0. For each input *i* ∈ {0, …, 15}, let *t_i_*_j_ denote bit j of ⌊√*i*⌋ and let *r_i_*_j_ = [*S*_j_]*_i_*_, *free*_⁄[*S*]_0_ denote the corresponding free output concentration divided by its total concentration. For each output bit, we computed the ON–OFF gap as the lowest signal among inputs with an expected output of 1 minus the highest signal among inputs with an expected output of 0.

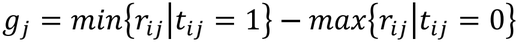

We scored each concentration profile by the smaller of the two gaps, g = min(g₁, g₂).

The dimerization mass-balance equations were solved using pairwise dissociation constants, and gradients were obtained by implicit differentiation. The logarithms of the total concentrations were optimized with L-BFGS-B. The minimized objective was the negative of a smooth log-sum-exp approximation to g, plus 5*10^-7^ times the mean optimized concentration expressed in nM. We decreased the smoothing parameter from 0.04 to 0.01 and then to 0.002, using the solution from each stage to initialize the next.

We first fitted each candidate from a single starting point and refined the 20 candidates with the largest *g* from eight starting points each. For the selected candidates, we rounded the concentrations to two significant figures and recalculated *g* with NUPACK and allowing complexes of up to three strands. We selected the circuit with one of the largest positive gaps. For Fig. 3d, we recalculated the free output concentrations with NUPACK using monomers and dimers. For each output separately, we divided the free concentration by the midpoint between its minimum and maximum across all 16 input combinations. A normalized value above 1 was assigned to bit 1.

### 6.8. Evolutionary algorithm for predefined response patterns search (Figure 4)

For this study, the functional human miRNA dataset (see section 6.1) was used, with fragments of the human MAZ mRNA serving as the target. To identify a gene fragment for use as the output oligonucleotide S, we partitioned the mRNA 3’ UTR-sequence (starts from position 1440) into 20-nt fragments and calculated the binding affinity of each fragment to each of the 647 miRNAs. We then selected the fragment that exhibited the greatest number of interactions with miRNAs having predicted dissociation constants below 1 nM. Using this algorithm, we selected fragment, spanning positions 2160 to 2180.

Consider a miRNA network, comprising a miRNA, designated as input, and an output oligonucleotide S, which is a short fragment of an mRNA of interest. In this network, we define input variable x and output variable y as:

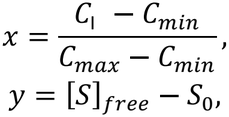

where C_I_ is the total concentration of input miRNA I, C_min_ and C_max_ are arbitrarily chosen minimum and maximum input concentrations, set to 0 and 100 nM respectively. The output variable Y is defined as centered equilibrium concentration of free S; S_0_ is a reference concentration (see table below).

Let X be the set of all x values of interest, f(x) the target function, and p the set of system parameters, such as selected miRNAs, their concentrations, etc. The objective function is defined as:

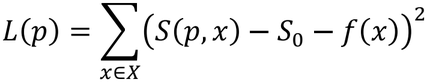

To minimize the objective function for a user-given f(x), we employed evolutionary approach. First, we built miRNA interaction graph, where an edge was drawn between two given miRNAs if their NUPACK-predicted dissociation constant was below 1 μM.

The system was initialized with two random miRNAs forming a connected graph with the S oligonucleotide. A constant population size of 1,000 candidate solutions was maintained throughout each epoch. For each solution, the optimal concentrations for all participants were determined via gradient-based optimization, as described in Section 6.3; all concentrations were restricted to 0-100 nM range. After that, the objective function was computed for each solution. A new generation of 1000 candidate solutions was formed from the current population according to an exponential fitness rule (with replacement):

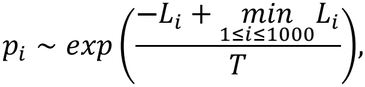

where p_i_ is the probability that solution i is selected, with replacement, to form a new generation; Li is the value of the objective function for solution i; and T = 1 is the algorithm temperature. After selection, the best-performing solutions are substantially more abundant in the population than the others.

Subsequently, all solutions in the new population underwent a mutation step. This mutation consisted of adding a new miRNA to an existing solution. The probability of adding a specific miRNA to a particular solution increased if that miRNA had many strong interactions with the miRNAs or the output oligonucleotide already present in the solution. Formally, let M denote the set of all 647 miRNAs (together with the output oligonucleotide), and let M_i_ denote the set of miRNAs contained in candidate solution i.

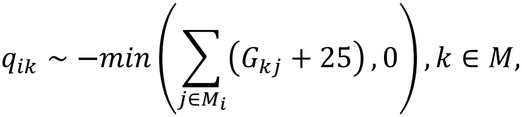

where q_ik_ is probability that miRNA k is added to the candidate solution i, G is Gibbs free energy, expressed in kJ*mole^-1^. This described optimization procedure was executed until the deviation from the target function fell below a predefined threshold (typically for 5-15 epochs). Finally, for each target response, we refined the non-input concentrations of the selected network while keeping its composition fixed, then used NUPACK to compute the equilibrium free S concentrations shown in Fig. 4d–h from the strand sets and concentrations reported in Supplementary Note 1.

| **Response profile** | **Absolute value**<br>Fig. 4d | **Gaussian**<br>Fig. 4e | **ReLU**<br>Fig. 4f | **Fifth power**<br>Fig. 4g | **Damped sine**<br>Fig. 4h |
|---|---|---|---|---|---|
| Target function *f*(*x*) | \|2*x* − 1\| | *e*<sup>−5(2*x*−1)<sup>2</sup></sup> | *max*(0, 2*x* − 1) | (2*x* − 1)<sup>5</sup> | *e*<sup>−2*x*</sup>*sin*(3*πx*) |
| Baseline *S*<sub>0</sub> | 2 nM | 1 nM | 2 nM | 1 nM | 2 nM |
| Number of evalua-tion points | 21 | 20 | 19 | 30 | 30 |

### 6.9. Comparison of natural miRNA and control RNA networks (Supplementary Note 2)

#### Generation of control RNA libraries

For this study, we used the functional human miRNA dataset comprising 647 unique RNA sequences (hereafter referred to as Native). Four types of control RNA libraries were generated, with ten independent realizations of each type:

1. Random: each miRNA sequence was replaced with a random RNA sequence of the same length, with nucleotides sampled independently and with equal probabilities.
2. Mono: each miRNA sequence was shuffled while preserving its mononucleotide composition.
3. Di: each miRNA sequence was shuffled while preserving its dinucleotide composition.
4. Tri: each miRNA sequence was shuffled while preserving its trinucleotide composition.

Sequence shuffling was performed using the uShuffle algorithm^65^ with *k* = 1, 2, and 3 for the Mono, Di, and Tri libraries, respectively. For each shuffled sequence, we verified the preservation of its length and the exact counts of all corresponding *k*-mers. In addition, the Di and Tri shuffling procedures preserved the first and last *k* − 1 nucleotides of each original sequence. The number of sequences identical to their parent miRNAs was 0 in all ten Di libraries and ranged from 19 to 42 of 647 per Tri library (mean, 5.0%). Only one parent miRNA had a single admissible sequence under the Tri constraints. Across the 45 pairs of libraries within each control type, the mean fraction of exact matches between sequences derived from the same parent miRNA was 0.007% for Di and 4.86% for Tri.

#### Affinity calculations and network topology analysis

For each RNA library, we calculated a symmetric 647 × 647 matrix of pairwise dissociation constants using NUPACK at 37 °C, as described in Section 6.2. Each library was represented as an undirected weighted graph, with vertices corresponding to individual RNA molecules and edge weights representing their predicted pairwise dissociation constants. Self-loops were excluded from the graph topology analysis.

To compare the connectivity of the networks, we calculated the four-step reachability parameter (*R*_4_), defined as the mean fraction of vertices reachable from a given vertex within no more than four edges. This parameter was evaluated both as a function of the *K_d_* threshold, retaining only interactions with dissociation constants below the specified threshold, and as a function of the number of retained edges, selected in order of increasing *K_d_*.

To quantify the proximity of each graph to a bipartite graph, we applied a maximum-cut heuristic to partition its vertices into two sets, maximizing the number of edges connecting vertices belonging to different sets. For each library and each edge count *m* in Fig. S9, we retained the *m* pairs with the lowest predicted K_d_ values and treated all retained edges equally. We ran a greedy maximum-cut search from 64 initial partitions. One partition separated sequences with more G than C from all other sequences. The remaining 63 were generated by randomly assigning vertices to the two sets using a fixed seed (173). At each step, we moved the vertex that gave the largest increase in the number of edges between the sets. The search stopped when no single move increased this number. We retained the partition with the most between-set edges, C_best_, and reported the within-set edge fraction B = (m-C_best_)/m. This fraction gives an upper bound on the minimum fraction of edges that must be removed to make the graph bipartite (this parameter is zero for a perfectly bipartite graph if an optimal partition is found).

For the cycle analysis, we retained the 1,576 strongest interactions in each graph and counted chordless cycles of lengths three to six. To assess whether the observed cycle counts could be explained by vertex degrees and nucleotide composition, each RNA sequence was assigned to one of three classes according to its guanine and cytosine contents: n_G_>n_C_, n_G_=n_C_ and n_G_<n_C_, where n_G_ and n_C_ denote the numbers of guanine and cytosine nucleotides, respectively. For each graph, we generated 32 rewired graphs preserving both the degree of each vertex^66^ and its number of neighbors belonging to each of the three sequence classes. Each replicate started from its corresponding observed graph and used 20 accepted double-edge swaps per retained edge. To propose a swap, we randomly selected two edges (*u,v*) and (*x*,*y*), randomly oriented the second edge, and proposed replacing them with (*u*,*y*) and (*x*,*v*). We accepted the swap if all four vertices were distinct, *u* and *x* belonged to the same G/C class, *v* and *y* belonged to the same G/C class, and both proposed edges were absent from the graph. The enrichment of cycles of a given length was quantified as the ratio of their observed number in the original graph to their mean number across the corresponding rewired graphs.

#### Comparison of the numbers of candidate logic gates

To compare the computational potential of the RNA libraries, we applied the logic gate search procedure described in Section 6.4 to each library using identical affinity thresholds and candidate selection criteria. The mRNA sequences of YLPM1 and BCL2 were segmented into 22-nt fragments using a sliding window with a one-nucleotide step. For each library, we calculated the dissociation constants between all RNA sequences and all mRNA fragments.

We considered three logic gate architectures, corresponding to linear interaction chains of increasing length: YES (S–Q–I), NOT (S–Q–M–I), and YES5 (S–Q–M_1_–M_2_–I). Here, YES5 denotes an extended implementation of the YES gate containing two additional mediator oligonucleotides. For all three architectures, the dissociation constants of interactions between adjacent molecules in the chain were required to be below *K*_targ_ = 10 pM, whereas those between non-adjacent molecules were required to exceed *K*_off_ = 100 nM. Each distinct assignment of RNA molecules to the roles of Q, M, and I (or Q, M_1_, M_2_, and I for YES5) was counted once, provided that at least one mRNA fragment satisfied all the corresponding affinity constraints.

#### Search for RNA sets implementing all 16 two-input Boolean functions

For this analysis, we used 22-nt fragments of FTL mRNA as candidate output oligonucleotides. The search procedure described in Section 6.6 was applied to the Native and all control libraries using *K*_targ_ = 300 pM and *K*_off_ = 3 nM. Briefly, candidate XOR and XNOR gates were identified and matched based on their common input oligonucleotides I_1_ and I_2_ and output oligonucleotide S. The resulting sets were extended by identifying an additional oligonucleotide M_5_ required for the implementation of the NOR gate. In addition to the absolute affinity thresholds, the search imposed relative affinity constraints, requiring the dissociation constants of successive interactions along the relevant S-to-I paths to satisfy the twofold criterion described in Section 6.6.

Each candidate set was subsequently evaluated using NUPACK equilibrium simulations, accounting for all pairwise interactions among the oligonucleotides present in the system. The total concentrations of S, Q-type, M-type, and I-type oligonucleotides were fixed at 0.5, 0.8, 2.2, and 5 nM, respectively, as in the implementation shown in Fig. 3c. All 16 Boolean functions were implemented by selecting the corresponding subsets of Q- and M-type oligonucleotides, while keeping the identities of S, I_1_, and I_2_ unchanged. For each function, four input combinations (00, 01, 10, and 11) were simulated, with the total concentration of each input oligonucleotide set to either 0 or 5 nM. For each candidate set, a common output threshold was defined as the midpoint between the minimum and maximum equilibrium concentrations of free S across all 64 simulated states. Outputs exceeding this threshold were classified as True, and all remaining outputs as False. A candidate set was considered functional only if all 64 predicted output states matched the corresponding Boolean truth tables. Both the total number of candidates satisfying the affinity constraints and the number of candidates passing this equilibrium-based validation were recorded.

Unless otherwise specified, quantitative comparisons across control libraries are reported as means ± s.d. across ten realizations of each library type. For cycle counts and cycle enrichment ratios in Fig. S10, the ranges across the ten realizations are shown.

### 6.10. MiRNA-based neural network (Figure 5)

For this study, HEK293T miRNA dataset was used (see section 6.1) with fragments of the human FDPS, CCT8 and MAZ mRNA serving as the targets. To identify gene fragments for use as the output oligonucleotides, we partitioned each mRNA sequence into 20-nt fragments and calculated the binding affinity of each fragment to each of the miRNAs. From each mRNA, we then selected the first fragment that exhibited at least 50 interactions with miRNAs having predicted dissociation constants below 100 nM.

The wine recognition dataset^67^ was randomly split into train and test parts at a 70:30 ratio. To encode the features as concentrations, the minimum and maximum values of each feature were calculated from the training dataset. Individual feature values were then linearly mapped to the 0–10 nM concentration range using these bounds.

Next, we formulate the objective function for a given network. When the inputs are introduced into the system at concentrations corresponding to this sample, we denote the equilibrium free concentrations of the output oligonucleotides by x_k_. We then compute the probability-like vector P_k_ as follows:

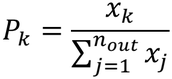

Let Y be the target one-hot vector, where Y_k_ = 1 if the true class is k and Y_k_ = 0 otherwise. The standard cross-entropy loss over the dataset is then computed as follows:

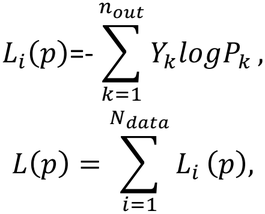

where L_i_(p) is the loss for dataset sample i, and L(p) is the loss over the dataset. The loss value is then normalized by the number of samples and classes. The optimization procedure is identical to that described in the Section 6.8, with the following differences: (1) the initial number of miRNAs and mRNA fragments is 13 + 3 = 16; and (2) in addition to random miRNA addition as a mutation step, we also employ random shuffling of the input oligonucleotides. At each shuffle step, two randomly selected non-output miRNAs are swapped so that they represent different features. Shuffle and addition mutations are alternated at each epoch. The optimization was carried out for 15 epochs. The concentrations of all species were capped at 10 nM. After optimization, the resulting network was pruned to remove low-concentration miRNAs with concentrations below 0.1 nM, as they did not contribute significantly to network performance.

## 7. Data availability

All data generated or analysed during this study are either included in this preprint and its Supplementary Information or available from the corresponding author upon request.

## 9. Declaration of generative AI and AI-assisted technologies in the writing process

During the preparation of this work the authors used generative AI in order to translate some parts of the original draft from Russian into English. After using it, all the authors reviewed and edited the content as needed and take full responsibility for the content of the preprint.

## 10. Author contributions

M.P.N. conceived the idea; N.O.C. wrote the code, designed, and performed the experiments, visualized data and wrote the original draft; E.S.K. wrote the code and performed optimizations related to continuous response patterns (Fig.4) and the miRNA neural network (Fig.5), reviewed and edited the manuscript; M.P.N. reviewed and edited the manuscript and supervised the project. All the authors have read and approved the final manuscript.

## 11. Acknowledgements

BioRender (https://BioRender.com, accessed November 2025) was used to create Figure 1a-b.

