## Supplementary Information for "Biocomputing and neural network-like capabilities of miRNA networks"

E-mail: nikitin.mp@talantiuspeh.ru, max.nikitin@gmail.com

### Supplementary note 1. Parameters of the logic gates and circuits

#### YES gate (in silico, Fig. S2)

Oligonucleotide sequences and concentrations

| ID | Natural source | Sequence, 5′-3′ | Concentration, nM |
|---|---|---|---|
| S | EEF1A1 [3095:3117] | AAUGCCUUCCCAUCAGCCAGUG | 10.1 |
| Q | hsa-miR-221-3p isomiR | AGCUACAUUGUCUGCUGGGUU | 10.6 |
| I | hsa-miR-10a-5p isomiR | UACCCUGUAGAUCCGAAUUUG | 9.9 |

Dissociation constants $K_d$ (M) predicted by NUPACK at 37 °C

| | S | Q | I |
|---|---|---|---|
| **S** | **5.68E-03** | | |
| **Q** | **9.47E-10** | **2.27E-05** | |
| **I** | **8.55E-04** | **7.39E-10** | **2.14E-04** |

#### NOT gate (in silico, Fig. S2)

Oligonucleotide sequences and concentrations

| ID | Natural source | Sequence, 5′-3′ | Concentration, nM |
|---|---|---|---|
| S | MIF mRNA [457:479] | GCUGUCUGCGCUGGCUCCACCC | 4.4 |
| Q | hsa-miR-106b-5p | UAAAGUGCUGACAGUGCAGAU | 5.5 |
| M | hsa-miR-17-3p isomiR | ACUGCAGUGAAGGCACUUGUA | 2.5 |
| I | hsa-miR-20a-5p isomiR | UAAAGUGCUUAUAGUGCAGGU | 57 |

Dissociation constants $K_d$ (M) predicted by NUPACK at 37 °C

| | S | Q | M | I |
|---|---|---|---|---|
| **S** | **1.59E-07** | | | |
| **Q** | **1.11E-10** | **1.39E-07** | | |
| **M** | **2.52E-05** | **2.71E-11** | **2.34E-03** | |
| **I** | **1.23E-07** | **2.48E-04** | **1.83E-10** | **7.15E-04** |

#### YES gate (in vitro, Fig. 2a)

Oligonucleotide sequences and concentrations

| ID | Natural source | Sequence, 5′-3′ | Concentration, nM |
|---|---|---|---|
| S | MCM7[1723:1745] | [Cy5]CAGGCCGGGGCUCCUCAGGAGU | 0.5 |
| Q | hsa-miR-1228-3p | UCACACCUGCCUCGCCCCCC[BHQ2] | 1 |
| I | hsa-miR-574-5p | UGAGUGUGUGUGUGUGAGUGUGU | 4 |

Dissociation constants $K_d$ (M) predicted by NUPACK at 37 °C

| | S | Q | I |
|---|---|---|---|
| **S** | 1.4E-07 | | |
| **Q** | 8.5E-10 | 9.1E-03 | |
| **I** | 4.1E-05 | 8.1E-11 | 2.6E-01 |

#### NOT gate (in vitro, Fig. 2b)

Oligonucleotide sequences and concentrations

| ID | Natural source | Sequence, 5′-3′ | Concentration, nM |
|---|---|---|---|
| S | MCM7[1723:1745] | [Cy5]CAGGCCGGGGCUCCUCAGGAGU | 1 |
| Q | hsa-miR-1228-3p | UCACACCUGCCUCGCCCCCC[BHQ2] | 2 |
| M | hsa-miR-664b-5p | UGGGCUAAGGGAGAUGAUUGGGUA | 6 |
| I | hsa-miR-4662a-5p | UUAGCCAAUUGUCCAUCUUUAG | 20 |

Dissociation constants $K_d$ (M) predicted by NUPACK at 37 °C

| | S | Q | M | I |
|---|---|---|---|---|
| **S** | 1.4E-07 | | | |
| **Q** | 8.5E-10 | 9.1E-03 | | |
| **M** | 2.1E-05 | 7.1E-11 | 1.5E-02 | |
| **I** | 4.1E-05 | 4.2E-03 | 8.5E-12 | 7.3E-05 |

#### Low-concentration YES gate (in vitro, Fig. S3)

Oligonucleotide sequences and concentrations

| ID | Natural source | Sequence, 5′-3′ | Concentration, nM |
|---|---|---|---|
| S | BCL2 [5073:5095] | [Cy5]CUCUGGCCCAGUGGGAAAAAUU | 0.05 |
| Q | hsa-miR-1260b | AUCCCACCACUGCCACCAU[BHQ2] | 0.1 |
| I | hsa-miR-574-5p | UGAGUGUGUGUGUGUGAGUGUGU | 0.4 |

Dissociation constants $K_d$ (M) predicted by NUPACK at 37 °C

| | S | Q | I |
|---|---|---|---|
| **S** | 1.0E-07 | | |
| **Q** | 3.0E-10 | 4.0E-02 | |
| **I** | 6.1E-03 | 2.8E-10 | 2.6E-01 |

#### OR gate (in vitro, Fig. 2c)

Oligonucleotide sequences and concentrations

| ID | Natural source | Sequence, 5′-3′ | Concentration, nM |
|---|---|---|---|
| S | MCM7[1723:1745] | [Cy5]CAGGCCGGGGCUCCUCAGGAGU | 1 |
| Q | hsa-miR-1228-3p | UCACACCUGCCUCGCCCCCC[BHQ2] | 2 |
| I1 | hsa-miR-574-5p | UGAGUGUGUGUGUGUGAGUGUGU | 3 |
| I2 | hsa-miR-664b-5p | UGGGCUAAGGGAGAUGAUUGGGUA | 6 |

Dissociation constants $K_d$ (M) predicted by NUPACK at 37 °C

| | S | Q | I1 | I2 |
|---|---|---|---|---|
| **S** | 1.4E-07 | | | |
| **Q** | 8.5E-10 | 9.1E-03 | | |
| **I1** | 4.1E-05 | 8.1E-11 | 2.6E-01 | |
| **I2** | 2.1E-05 | 7.1E-11 | 1.1E-03 | 1.5E-02 |

#### NOR gate (in vitro, Fig. 2d)

Oligonucleotide sequences and concentrations

| ID | Natural source | Sequence, 5′-3′ | Concentration, nM |
|---|---|---|---|
| S | MCM7[1723:1745] | [Cy5]CAGGCCGGGGCUCCUCAGGAGU | 5 |
| Q | hsa-miR-1228-3p | UCACACCUGCCUCGCCCCCC[BHQ2] | 10 |
| M | hsa-miR-664b-5p | UGGGCUAAGGGAGAUGAUUGGGUA | 30 |
| I1 | hsa-miR-517a-3p | AUCGUGCAUCCCUUUAGAGUGU | 200 |
| I2 | hsa-miR-4662a-5p | UUAGCCAAUUGUCCAUCUUUAG | 100 |

Dissociation constants $K_d$ (M) predicted by NUPACK at 37 °C

| | S | Q | M | I1 | I2 |
|---|---|---|---|---|---|
| **S** | 1.4E-07 | | | | |
| **Q** | 8.5E-10 | 9.1E-03 | | | |
| **M** | 2.1E-05 | 7.1E-11 | 1.5E-02 | | |
| **I1** | 1.6E-04 | 1.9E-04 | 8.4E-11 | 3.1E-05 | |
| **I2** | 4.1E-05 | 4.2E-03 | 8.5E-12 | 2.8E-03 | 7.3E-05 |

#### AND gate (in vitro, Fig. 2e)

Oligonucleotide sequences and concentrations

| ID | Natural source | Sequence, 5′-3′ | Concentration, nM |
|---|---|---|---|
| S | BCL2[5073:5095] | [Cy5]CUCUGGCCCAGUGGGAAAAAUU | 10 |
| Q1 | hsa-miR-320b | AAAAGCUGGGUUGAGAGGGCAA[BHQ2] | 30 |
| Q2 | hsa-miR-1260b | AUCCCACCACUGCCACCAU[BHQ2] | 9.5 |
| I1 | hsa-miR-204-5p | UUCCCUUUGUCAUCCUAUGCCU | 100 |
| I2 | hsa-miR-574-5p | UGAGUGUGUGUGUGUGAGUGUGU | 10 |

Dissociation constants $K_d$ (M) predicted by NUPACK at 37 °C

| | S | Q1 | Q2 | I1 | I2 |
|---|---|---|---|---|---|
| **S** | 1.0E-07 | | | | |
| **Q1** | 1.2E-09 | 8.1E-04 | | | |
| **Q2** | 3.0E-10 | 3.6E-06 | 4.0E-02 | | |
| **I1** | 1.7E-06 | 6.3E-11 | 2.0E-02 | 1.8E-02 | |
| **I2** | 6.1E-03 | 8.3E-03 | 2.8E-10 | 8.1E-06 | 2.6E-01 |

#### XOR gate (in vitro, Fig. 2f)

Oligonucleotide sequences and concentrations

| ID | Natural source | Sequence, 5′-3′ | Concentration, nM |
|---|---|---|---|
| S | BCL2[5073:5095] | [Cy5]CUCUGGCCCAGUGGGAAAAAUU | 10 |
| Q1 | hsa-miR-320b | AAAAGCUGGGUUGAGAGGGCAA[BHQ2] | 40 |
| Q2 | hsa-miR-1260b | AUCCCACCACUGCCACCAU[BHQ2] | 9.5 |
| M1 | hsa-miR-204-5p | UUCCCUUUGUCAUCCUAUGCCU | 80 |
| M2 | hsa-miR-30b-5p | UGUAAACAUCCUACACUCAGCU | 40 |
| I1 | hsa-miR-3960 | GGCGGCGGCGGAGGCGGGGG | 400 |
| I2 | hsa-miR-574-5p | UGAGUGUGUGUGUGUGAGUGUGU | 300 |

Dissociation constants $K_d$ (M) predicted by NUPACK at 37 °C

| | S | Q1 | Q2 | M1 | M2 | I1 | I2 |
|---|---|---|---|---|---|---|---|
| **S** | 1.0E-07 | | | | | | |
| **Q1** | 1.2E-09 | 8.1E-04 | | | | | |
| **Q2** | 3.0E-10 | 3.6E-06 | 4.0E-02 | | | | |
| **M1** | 1.7E-06 | 6.3E-11 | 2.0E-02 | 1.8E-02 | | | |
| **M2** | 1.9E-05 | 3.5E-10 | 7.2E-03 | 1.3E-02 | 2.2E-03 | | |
| **I1** | 9.2E-06 | 5.5E-03 | 1.4E-14 | 1.8E-12 | 7.3E-06 | 2.2E-04 | |
| **I2** | 6.1E-03 | 8.3E-03 | 2.8E-10 | 8.1E-06 | 7.8E-11 | 6.9E-05 | 2.6E-01 |

#### $I_1$ OR NOT $I_2$ gate (in vitro, Fig. 2g)

Oligonucleotide sequences and concentrations

| ID | Natural source | Sequence, 5′-3′ | Concentration, nM |
|---|---|---|---|
| S | BCL2[5073:5095] | [Cy5]CUCUGGCCCAGUGGGAAAAAUU | 5 |
| Q | hsa-miR-320b | AAAAGCUGGGUUGAGAGGGCAA[BHQ2] | 20 |
| M | hsa-miR-30b-5p | UGUAAACAUCCUACACUCAGCU | 30 |
| I1 | hsa-miR-204-5p | UUCCCUUUGUCAUCCUAUGCCU | 60 |
| I2 | hsa-miR-574-5p | UGAGUGUGUGUGUGUGAGUGUGU | 100 |

Dissociation constants $K_d$ (M) predicted by NUPACK at 37 °C

| | S | Q | M | I1 | I2 |
|---|---|---|---|---|---|
| **S** | 1.0E-07 | | | | |
| **Q** | 1.2E-09 | 8.1E-04 | | | |
| **M** | 1.9E-05 | 3.5E-10 | 2.2E-03 | | |
| **I1** | 1.7E-06 | 6.3E-11 | 1.3E-02 | 1.8E-02 | |
| **I2** | 6.1E-03 | 8.3E-03 | 7.8E-11 | 8.1E-06 | 2.6E-01 |

#### $I_1$ AND NOT $I_2$ gate (in vitro, Fig. 2h)

Oligonucleotide sequences and concentrations

| ID | Natural source | Sequence, 5′-3′ | Concentration, nM |
|---|---|---|---|
| S | BCL2[5073:5095] | [Cy5]CUCUGGCCCAGUGGGAAAAAUU | 5 |
| Q1 | hsa-miR-324-3p | CCCACUGCCCCAGGUGCUGCUGG[BHQ2] | 30 |
| Q2 | hsa-miR-320b | AAAAGCUGGGUUGAGAGGGCAA[BHQ2] | 20 |
| M | hsa-miR-30b-5p | UGUAAACAUCCUACACUCAGCU | 40 |
| I1 | hsa-miR-214-3p | ACAGCAGGCACAGACAGGCAGU | 40 |
| I2 | hsa-miR-574-5p | UGAGUGUGUGUGUGUGAGUGUGU | 200 |

Dissociation constants $K_d$ (M) predicted by NUPACK at 37 °C

| | S | Q1 | Q2 | M | I1 | I2 |
|---|---|---|---|---|---|---|
| **S** | 1.0E-07 | | | | | |
| **Q1** | 5.6E-10 | 1.1E-04 | | | | |
| **Q2** | 1.2E-09 | 1.2E-06 | 8.1E-04 | | | |
| **M** | 1.9E-05 | 9.4E-05 | 3.5E-10 | 2.2E-03 | | |
| **I1** | 9.3E-05 | 6.6E-13 | 2.1E-04 | 4.2E-03 | 1.5E-02 | |
| **I2** | 6.1E-03 | 1.0E-05 | 8.3E-03 | 7.8E-11 | 1.3E-12 | 2.6E-01 |

#### 16 logic gates with the same inputs and output (in silico, Fig. 3c)

Oligonucleotide sequences and concentrations

| ID | Natural source | Sequence, 5′-3′ | Concentration, nM |
|---|---|---|---|
| S | FTL[292:314] | CUCUCUCUGGGCUUCUAUUUCG | 0.5 |
| Q1 | hsa-miR-629-3p | GUUCUCCCAACGUAAGCCCAGC | 0.8 |
| Q2 | hsa-miR-423-5p | UGAGGGGCAGAGAGCGAGACUUU | 0.8 |
| Q3 | hsa-miR-3198 | GUGGAGUCCUGGGGAAUGGAGA | 0.8 |
| Q4 | hsa-let-7e-5p | UGAGGUAGGAGGUUGUAUAGUU | 0.8 |
| M1 | hsa-miR-1268a | CGGGCGUGGUGGUGGGGG | 2.2 |
| M2 | hsa-miR-1285-3p | UCUGGGCAACAAAGUGAGACCU | 2.2 |
| M3 | hsa-miR-1915-3p | CCCCAGGGCGACGCGGCGGG | 2.2 |
| M4 | hsa-miR-6503-3p | GGGACUAGGAUGCAGACCUCC | 2.2 |
| M5 | hsa-miR-365a-5p | AGGGACUUUUGGGGGCAGAUGUG | 2.2 |
| I1 | hsa-miR-1228-3p | UCACACCUGCCUCGCCCCCC | 5 |
| I2 | hsa-miR-6503-5p | AGGUCUGCAUUCAAAUCCCCAGA | 5 |

Dissociation constants $K_d$ (M) predicted by NUPACK at 37 °C

| | S | Q1 | Q2 | Q3 | Q4 | M1 | M2 | M3 | M4 | M5 | I1 | I2 |
|---|---|---|---|---|---|---|---|---|---|---|---|---|
| **S** | 1.5E-03 | | | | | | | | | | | |
| **Q1** | 1.2E-10 | 1.6E-03 | | | | | | | | | | |
| **Q2** | 2.6E-11 | 1.7E-08 | 1.7E-02 | | | | | | | | | |
| **Q3** | 6.4E-11 | 1.0E-07 | 1.2E-03 | 7.8E-06 | | | | | | | | |
| **Q4** | 2.5E-10 | 1.4E-06 | 9.9E-04 | 3.6E-03 | 6.0E-04 | | | | | | | |
| **M1** | 9.4E-08 | 4.3E-13 | 9.2E-03 | 5.2E-03 | 3.4E-02 | 2.4E-04 | | | | | | |
| **M2** | 9.5E-06 | 7.3E-11 | 2.1E-03 | 6.5E-04 | 1.5E-05 | 2.6E-04 | 3.0E-02 | | | | | |
| **M3** | 6.2E-07 | 7.2E-09 | 2.7E-04 | 6.2E-13 | 1.6E-02 | 2.5E-11 | 1.0E-04 | 7.8E-06 | | | | |
| **M4** | 1.9E-06 | 5.6E-06 | 1.1E-04 | 2.0E-05 | 2.7E-10 | 3.2E-04 | 5.7E-03 | 8.8E-03 | 3.1E-06 | | | |
| **M5** | 1.2E-05 | 5.3E-11 | 7.5E-02 | 8.6E-05 | 2.7E-03 | 8.0E-02 | 2.0E-05 | 9.2E-05 | 3.0E-03 | 1.8E-01 | | |
| **I1** | 3.1E-06 | 2.4E-03 | 1.8E-13 | 1.1E-06 | 1.6E-12 | 1.9E-16 | 2.3E-07 | 5.3E-13 | 4.1E-07 | 6.5E-13 | 9.1E-03 | |
| **I2** | 6.6E-07 | 1.5E-04 | 5.4E-12 | 9.1E-11 | 1.2E-05 | 5.6E-08 | 6.3E-13 | 4.0E-04 | 3.4E-17 | 3.6E-12 | 1.9E-04 | 1.6E-03 |

#### Square root of a 4-bit number (in silico, Fig. 3d)

##### Oligonucleotide sequences and concentrations

| ID | Natural source | Sequence, 5′-3′ | Concentration, nM |
|---|---|---|---|
| S1 | YLPM1[5754:5776] | UUUGGAGGACCUGCACCCAGAG | 0.5 |
| S2 | BCL2[5818:5840] | AUGGCUCAAAGUGCAGCUCCGU | 0.5 |
| Q1 | hsa-miR-657 | GGCAGGUUCUCACCCUCUCUAGG | 0.58 |
| Q2 | hsa-miR-744-5p | UGCGGGGCUAGGGCUAACAGCA | 1.1 |
| M1 | hsa-miR-652-3p | AAUGGCGCCACUAGGGUUGUG | 5.1 |
| M2 | hsa-miR-1260b | AUCCCACCACUGCCACCAU | 1.9 |
| M3 | hsa-miR-513a-5p | UUCACAGGGAGGUGUCAU | 8.6 |
| M4 | hsa-miR-30a-3p | CUUUCAGUCGGAUGUUUGCAGC | 10 |
| X12 | hsa-miR-1306-3p | ACGUUGGCUCUGGUGGUG | 1.8 |
| X23 | hsa-miR-328-3p | CUGGCCCUCUCUGCCCUUCCGU | 2.8 |
| X24 | hsa-miR-92b-3p | UAUUGCACUCGUCCCGGCCUCC | 4.4 |
| I1 | hsa-miR-652-5p | CAACCCUAGGAGAGGGUGCCAUUCA | 10 |
| I2 | hsa-miR-197-5p | CGGGUAGAGAGGGCAGUGGGAGG | 10 |
| I3 | hsa-miR-514b-3p | AUUGACACCUCUGUGAGUGGA | 10 |
| I4 | hsa-miR-30d-5p | UGUAAACAUCCCCGACUGGAAG | 10 |

##### Dissociation constants $K_d$ (M) predicted by NUPACK at 37 °C

| | S1 | S2 | Q1 | Q2 | M1 | M2 | M3 | M4 | X12 | X23 | X24 | I1 | I2 | I3 | I4 |
|---|---|---|---|---|---|---|---|---|---|---|---|---|---|---|---|
| **S1** | 4.1E-04 | | | | | | | | | | | | | | |
| **S2** | 1.6E-07 | 7.5E-03 | | | | | | | | | | | | | |
| **Q1** | 1.4E-10 | 4.7E-03 | 6.8E-04 | | | | | | | | | | | | |
| **Q2** | 2.0E-06 | 1.1E-10 | 7.8E-06 | 5.8E-05 | | | | | | | | | | | |
| **M1** | 4.3E-02 | 1.1E-05 | 2.1E-03 | 8.6E-05 | 4.7E-07 | | | | | | | | | | |
| **M2** | 3.3E-03 | 8.5E-05 | 4.9E-07 | 3.7E-07 | 8.7E-06 | 4.0E-02 | | | | | | | | | |
| **M3** | 5.1E-04 | 3.2E-06 | 2.2E-07 | 3.0E-02 | 3.5E-07 | 3.2E-06 | 5.9E-02 | | | | | | | | |
| **M4** | 4.5E-03 | 3.1E-06 | 3.2E-05 | 2.6E-04 | 4.7E-03 | 6.9E-06 | 2.3E-03 | 1.9E-05 | | | | | | | |
| **X12** | 6.8E-06 | 8.0E-05 | 8.0E-05 | 1.7E-11 | 4.4E-12 | 8.2E-14 | 2.1E-06 | 9.1E-07 | 2.6E-04 | | | | | | |
| **X23** | 1.6E-04 | 4.2E-03 | 5.3E-05 | 5.0E-11 | 8.6E-06 | 1.1E-03 | 3.6E-11 | 6.4E-06 | 2.9E-05 | 5.1E-03 | | | | | |
| **X24** | 1.3E-06 | 7.6E-08 | 2.9E-05 | 6.5E-11 | 3.7E-05 | 1.4E-04 | 1.5E-08 | 9.0E-12 | 2.1E-08 | 4.1E-05 | 3.0E-06 | | | | |
| **I1** | 5.3E-03 | 2.2E-03 | 2.6E-11 | 2.0E-03 | 1.3E-12 | 3.7E-03 | 2.3E-03 | 2.6E-04 | 2.1E-05 | 1.4E-07 | 2.0E-06 | 4.3E-02 | | | |
| **I2** | 1.1E-05 | 2.8E-07 | 2.3E-14 | 1.9E-03 | 2.2E-04 | 2.8E-16 | 4.0E-04 | 1.3E-07 | 1.1E-07 | 1.8E-20 | 1.9E-12 | 4.2E-06 | 2.8E-03 | | |
| **I3** | 3.6E-03 | 2.3E-03 | 6.1E-04 | 7.0E-03 | 7.2E-06 | 1.9E-06 | 6.2E-14 | 3.5E-05 | 6.2E-08 | 4.0E-03 | 8.0E-06 | 1.1E-05 | 2.5E-07 | 1.3E-02 | |
| **I4** | 7.1E-03 | 5.7E-02 | 1.5E-03 | 1.0E-05 | 3.9E-04 | 6.6E-03 | 4.9E-07 | 9.0E-18 | 1.5E-05 | 1.3E-05 | 6.2E-04 | 2.7E-04 | 1.0E-07 | 2.6E-02 | 1.1E-02 |

#### Absolute-value response (in silico, Fig. 4d)

Oligonucleotide sequences and concentrations

| ID | Natural source | Sequence, 5′-3′ | Concentration, nM |
|---|---|---|---|
| S | MAZ[2160:2180] | UAAGGUGGUAUGGGGGGUUG | 95.57 |
| I | hsa-miR-493-5p | UUGUACAUGGUAGGCUUUCAUU | 0–100 |
| M1 | hsa-miR-493-3p | UGAAGGUCUACUGUGUGCCAGG | 50.57 |
| M2 | hsa-miR-320d | AAAAGCUGGGUUGAGAGGA | 15.45 |
| M3 | hsa-miR-1224-5p | GUGAGGACUCGGGAGGUGG | 12.53 |
| M4 | hsa-miR-325 | CCUAGUAGGUGUCCAGUAAGUGU | 29.61 |
| M5 | hsa-miR-149-5p | UCUGGCUCCGUGUCUUCACUCCC | 66.53 |
| M6 | hsa-miR-125b-5p | UCCCUGAGACCCUAACUUGUGA | 77.16 |
| M7 | hsa-miR-345-5p | GCUGACUCCUAGUCCAGGGCUC | 45.83 |
| M8 | hsa-miR-5571-5p | CAAUUCUCAAAGGAGCCUCCC | 28.07 |

Dissociation constants $K_d$ (M) predicted by NUPACK at 37 °C

| | I | M1 | M2 | M3 | M4 | M5 | M6 | M7 | M8 | S |
|---|---|---|---|---|---|---|---|---|---|---|
| **I** | 5.5E-07 | | | | | | | | | |
| **M1** | 8.2E-17 | 2.9E-06 | | | | | | | | |
| **M2** | 4.3E-05 | 2.6E-04 | 5.3E-06 | | | | | | | |
| **M3** | 1.1E-04 | 3.8E-05 | 4.4E-06 | 5.6E-08 | | | | | | |
| **M4** | 1.6E-06 | 3.3E-06 | 9.4E-08 | 4.5E-06 | 3.1E-07 | | | | | |
| **M5** | 3.2E-07 | 7.5E-09 | 5.0E-06 | 7.6E-14 | 9.5E-06 | 2.6E-03 | | | | |
| **M6** | 2.8E-09 | 7.6E-06 | 3.2E-09 | 4.9E-10 | 2.2E-09 | 2.8E-04 | 4.8E-03 | | | |
| **M7** | 1.2E-03 | 1.3E-03 | 3.4E-06 | 1.5E-09 | 1.8E-07 | 2.2E-04 | 7.6E-07 | 6.9E-05 | | |
| **M8** | 7.9E-08 | 1.6E-03 | 6.6E-07 | 1.9E-09 | 2.3E-05 | 4.2E-08 | 1.3E-05 | 1.5E-05 | 2.6E-07 | |
| **S** | 9.3E-06 | 3.1E-07 | 6.7E-03 | 2.4E-04 | 1.3E-05 | 1.2E-09 | 1.6E-10 | 2.7E-08 | 2.0E-09 | 3.6E-03 |

#### Gaussian response (in silico, Fig. 4e)

Oligonucleotide sequences and concentrations

| ID | Natural source | Sequence, 5′-3′ | Concentration, nM |
|---|---|---|---|
| S | MAZ [2160: 2180] | UAAGGUGGUAUGGGGGGUUG | 53.67 |
| I | hsa-miR-450a-2-3p | AUUGGGGACAUUUUGCAUUCAU | 0–100 |
| M1 | hsa-miR-448 | UUGCAUAUGUAGGAUGUCCCAU | 76.91 |
| M2 | hsa-miR-450b-5p | UUUUGCAAUAUGUUCCUGAAUA | 10.77 |
| M3 | hsa-miR-338-5p | AACAAUAUCCUGGUGCUGAGUG | 17.74 |
| M4 | hsa-miR-30b-5p | UGUAAACAUCCUACACUCAGCU | 65.44 |
| M5 | hsa-miR-532-5p | CAUGCCUUGAGUGUAGGACCGU | 6.83 |
| M6 | hsa-miR-4713-5p | UUCUCCCACUACCAGGCUCCCA | 39.99 |
| M7 | hsa-miR-455-3p | GCAGUCCAUGGGCAUAUACAC | 11.63 |
| M8 | hsa-miR-25-3p | CAUUGCACUUGUCUCGGUCUGA | 8.98 |
| M9 | hsa-miR-615-5p | GGGGGUCCCCGGUGCUCGGAUC | 5.21 |

Dissociation constants $K_d$ (M) predicted by NUPACK at 37 °C

| | I | M1 | M2 | M3 | M4 | M5 | M6 | M7 | M8 | M9 | S |
|---|---|---|---|---|---|---|---|---|---|---|---|
| **I** | 4.3E-03 | | | | | | | | | | |
| **M1** | 5.9E-14 | 6.2E-08 | | | | | | | | | |
| **M2** | 2.8E-13 | 5.3E-06 | 2.0E-05 | | | | | | | | |
| **M3** | 4.3E-06 | 2.2E-08 | 3.1E-04 | 9.1E-06 | | | | | | | |
| **M4** | 1.1E-05 | 6.8E-11 | 4.0E-04 | 3.1E-10 | 2.2E-03 | | | | | | |
| **M5** | 8.7E-08 | 4.7E-04 | 1.1E-04 | 3.4E-06 | 2.2E-13 | 1.1E-04 | | | | | |
| **M6** | 6.4E-06 | 4.3E-04 | 1.1E-04 | 1.7E-09 | 2.2E-03 | 1.3E-08 | 3.0E-03 | | | | |
| **M7** | 3.3E-05 | 3.5E-07 | 1.3E-06 | 1.1E-07 | 2.1E-04 | 5.5E-08 | 7.1E-05 | 4.8E-12 | | | |
| **M8** | 1.0E-08 | 2.3E-04 | 2.3E-05 | 8.7E-07 | 7.1E-04 | 3.3E-07 | 4.4E-06 | 1.3E-07 | 1.1E-05 | | |
| **M9** | 1.2E-07 | 7.3E-07 | 5.0E-04 | 8.9E-09 | 7.9E-05 | 5.9E-07 | 7.5E-11 | 1.6E-07 | 1.5E-05 | 1.6E-08 | |
| **S** | 6.0E-05 | 4.3E-08 | 1.4E-05 | 2.6E-10 | 3.2E-09 | 3.2E-06 | 9.6E-14 | 1.2E-06 | 5.0E-06 | 9.7E-10 | 3.6E-03 |

#### Rectified linear response (in silico, Fig. 4f)

Oligonucleotide sequences and concentrations

| ID | Natural source | Sequence, 5′-3′ | Concentration, nM |
|---|---|---|---|
| S | MAZ [2160: 2180] | UAAGGUGGUAUGGGGGGUUG | 94.63 |
| I | hsa-miR-450a-2-3p | AUUGGGGACAUUUUGCAUUCAU | 0–100 |
| M1 | hsa-miR-1270 | CUGGAGAUAUGGAAGAGCUGUGU | 37.16 |
| M2 | hsa-miR-139-5p | UCUACAGUGCACGUGUCUCCAGU | 86.52 |
| M3 | hsa-miR-4662a-5p | UUAGCCAAUUGUCCAUCUUUAG | 27.29 |
| M4 | hsa-miR-1296-5p | UUAGGGCCCUGGCUCCAUCUCC | 28.62 |
| M5 | hsa-miR-519d-3p | CAAAGUGCCUCCCUUUAGAGUG | 65.71 |
| M6 | hsa-miR-361-5p | UUAUCAGAAUCUCCAGGGGUAC | 4.68 |

Dissociation constants $K_d$ (M) predicted by NUPACK at 37 °C

| | I | M1 | M2 | M3 | M4 | M5 | M6 | S |
|---|---|---|---|---|---|---|---|---|
| **I** | 4.3E-03 | | | | | | | |
| **M1** | 3.5E-04 | 1.8E-03 | | | | | | |
| **M2** | 1.6E-14 | 6.7E-16 | 5.7E-10 | | | | | |
| **M3** | 2.7E-08 | 5.0E-09 | 4.2E-04 | 7.3E-05 | | | | |
| **M4** | 2.9E-04 | 1.7E-08 | 4.2E-03 | 2.8E-07 | 1.3E-09 | | | |
| **M5** | 5.4E-08 | 1.0E-05 | 1.4E-05 | 2.7E-03 | 7.5E-04 | 6.8E-04 | | |
| **M6** | 3.5E-07 | 1.9E-09 | 7.3E-05 | 3.1E-04 | 3.9E-07 | 3.5E-07 | 5.9E-07 | |
| **S** | 6.0E-05 | 5.6E-03 | 8.4E-07 | 5.2E-12 | 5.0E-11 | 1.4E-09 | 2.6E-07 | 3.6E-03 |

#### Fifth-power response (in silico, Fig. 4g)

Oligonucleotide sequences and concentrations

| ID | Natural source | Sequence, 5′-3′ | Concentration, nM |
|---|---|---|---|
| S | MAZ [2160: 2180] | UAAGGUGGUAUGGGGGGUUG | 38.05 |
| I | hsa-miR-1268a | CGGGCGUGGUGGUGGGGG | 0–100 |
| M1 | hsa-miR-106b-3p | CCGCACUGUGGGUACUUGCUGC | 71.28 |
| M2 | hsa-miR-1537-3p | AAAACCGUCUAGUUACAGUUGU | 52.90 |
| M3 | hsa-miR-4662a-5p | UUAGCCAAUUGUCCAUCUUUAG | 19.39 |
| M4 | hsa-miR-34b-3p | CAAUCACUAACUCCACUGCCAU | 7.40 |
| M5 | hsa-miR-3162-5p | UUAGGGAGUAGAAGGGUGGGGAG | 82.01 |
| M6 | hsa-miR-4713-5p | UUCUCCCACUACCAGGCUCCCA | 92.88 |

Dissociation constants $K_d$ (M) predicted by NUPACK at 37 °C

| | I | M1 | M2 | M3 | M4 | M5 | M6 | S |
|---|---|---|---|---|---|---|---|---|
| **I** | 2.4E-04 | | | | | | | |
| **M1** | 5.8E-07 | 2.4E-07 | | | | | | |
| **M2** | 3.9E-06 | 2.7E-05 | 4.5E-04 | | | | | |
| **M3** | 1.3E-08 | 3.2E-05 | 2.6E-05 | 7.3E-05 | | | | |
| **M4** | 2.2E-14 | 1.2E-05 | 2.2E-04 | 4.7E-03 | 3.7E-02 | | | |
| **M5** | 2.6E-02 | 8.0E-11 | 2.7E-07 | 1.5E-09 | 9.9E-11 | 2.3E-01 | | |
| **M6** | 1.1E-21 | 1.0E-05 | 5.0E-04 | 2.2E-05 | 1.4E-04 | 3.1E-17 | 3.0E-03 | |
| **S** | 2.5E-03 | 1.0E-05 | 4.2E-09 | 5.2E-12 | 2.7E-12 | 7.9E-02 | 9.6E-14 | 3.6E-03 |

#### Damped sinusoidal response (in silico, Fig. 4h)

Oligonucleotide sequences and concentrations

| ID | Natural source | Sequence, 5′-3′ | Concentration, nM |
|---|---|---|---|
| S | MAZ [2160: 2180] | UAAGGUGGUAUGGGGGGUUG | 9.11 |
| I | hsa-miR-762 | GGGGCUGGGGCCGGGGCCGAGC | 0–100 |
| M1 | hsa-miR-139-3p | UGGAGACGCGGCCCUGUUGGAGU | 40.14 |
| M2 | hsa-miR-671-3p | UCCGGUUCUCAGGGCUCCACC | 69.15 |
| M3 | hsa-miR-636 | UGUGCUUGCUCGUCCCGCCCGCA | 3.27 |
| M4 | hsa-miR-3960 | GGCGGCGGCGGAGGCGGGGG | 94.73 |
| M5 | hsa-miR-1908-3p | CCGGCCGCCGGCUCCGCCCCG | 81.32 |
| M6 | hsa-miR-3622a-5p | CAGGCACGGGAGCUCAGGUGAG | 8.93 |
| M7 | hsa-miR-486-5p | UCCUGUACUGAGCUGCCCCGAG | 53.83 |
| M8 | hsa-miR-615-5p | GGGGGUCCCCGGUGCUCGGAUC | 64.90 |

Dissociation constants $K_d$ (M) predicted by NUPACK at 37 °C

| | I | M1 | M2 | M3 | M4 | M5 | M6 | M7 | M8 | S |
|---|---|---|---|---|---|---|---|---|---|---|
| **I** | 2.8E-10 | | | | | | | | | |
| **M1** | 2.1E-08 | 3.4E-07 | | | | | | | | |
| **M2** | 1.2E-10 | 7.5E-10 | 9.7E-06 | | | | | | | |
| **M3** | 9.0E-12 | 1.6E-06 | 5.5E-04 | 1.5E-02 | | | | | | |
| **M4** | 1.2E-04 | 5.3E-09 | 5.2E-08 | 2.6E-13 | 2.2E-04 | | | | | |
| **M5** | 1.1E-21 | 4.1E-11 | 3.2E-05 | 5.1E-03 | 2.5E-17 | 3.6E-10 | | | | |
| **M6** | 5.2E-06 | 1.4E-06 | 2.0E-08 | 2.9E-08 | 1.9E-02 | 1.8E-09 | 1.4E-10 | | | |
| **M7** | 9.4E-09 | 4.1E-08 | 1.0E-07 | 6.3E-05 | 2.7E-14 | 6.9E-07 | 3.2E-12 | 9.3E-05 | | |
| **M8** | 6.0E-10 | 4.9E-07 | 8.6E-11 | 2.6E-05 | 8.0E-07 | 1.6E-12 | 3.0E-09 | 5.3E-12 | 1.6E-08 | |
| **S** | 1.3E-02 | 5.6E-07 | 8.6E-08 | 2.1E-10 | 3.8E-03 | 4.9E-13 | 2.0E-03 | 1.0E-09 | 9.7E-10 | 3.6E-03 |

#### Wine classification network (in silico, Fig. 5b–d)

Oligonucleotide sequences and concentrations

| ID | Natural source | Sequence, 5′-3′ | Concentration, nM | Encoded feature or role |
|---|---|---|---|---|
| I1 | miR-27b-3p isomiR | GUUCACAGUGGCUAAGUUCUG | Varies | Alcohol |
| I2 | miR-200c-3p isomiR | UAAUACUGCCGGGUAAUGAUG | Varies | Malic acid |
| I3 | miR-181a-3p isomiR | CCAUCGACCGUUGAUUGUACC | Varies | Ash |
| I4 | miR-30d-5p isomiR | UAAACAUCCCCGACUGGAAGC | Varies | Alkalinity of ash |
| I5 | miR-766-3p isomiR | CUCCAGCCCCACAGCCUCAGC | Varies | Magnesium |
| I6 | miR-216a-5p isomiR | UAAUCUCAGCUGGCAACUGUG | Varies | Total phenols |
| I7 | miR-483-5p isomiR | AGACGGGAGGAAAGAAGGGAG | Varies | Flavonoids |
| I8 | miR-7851-3p isomiR | UACCUGGGAGACUGAGGUUGG | Varies | Nonflavonoid phenols |
| I9 | miR-5581-3p isomiR | UUCCAUGCCUCCUAGAAGUUC | Varies | Proanthocyanins |
| I10 | miR-221-3p isomiR | GCUACAUUGUCUGCUGGGUUU | Varies | Color intensity |
| I11 | miR-3679-5p isomiR | UGAGGAUAUGGCAGGGAAGGG | Varies | Hue |
| I12 | miR-576-3p isomiR | AAGAUGUGGAAAAAUUGGAAU | Varies | OD280/OD315 of diluted wines |
| I13 | MIR12136-locus small RNA | AGCUUUGGGGGGUUCGAUUCC | Varies | Proline |
| M1 | miR-30b-3p isomiR | CUGGGAGGUGGAUGUUUACUU | 1.71 | Processing |
| M2 | miR-766-5p isomiR | AGGAGGAAUUGGUGCUGGUCU | 4.70 | Processing |
| M3 | miR-181b-5p isomiR | AACAUUCAUUGCUGUCGGUGG | 7.66 | Processing |
| S1 | FDPS[20:40] | GACCGAGCAGGAAUCCGUAU | 0.19 | Class 1 |
| S2 | CCT8[20:40] | UCCGAGCGGUCGCGUGAACU | 2.82 | Class 2 |
| S3 | MAZ[0:20] | CUCUUUUCCUCCCUCCCGCC | 5.54 | Class 3 |

Dissociation constants $K_d$ (M) predicted by NUPACK at 37 °C

| | I1 | I2 | I3 | I4 | I5 | I6 | I7 | I8 | I9 | I10 | I11 | I12 | I13 | M1 | M2 | M3 | S1 | S2 | S3 |
|---|---|---|---|---|---|---|---|---|---|---|---|---|---|---|---|---|---|---|---|
| **I1** | 4.6E-06 | | | | | | | | | | | | | | | | | | |
| **I2** | 3.6E-04 | 1.3E-06 | | | | | | | | | | | | | | | | | |
| **I3** | 1.6E-03 | 9.8E-04 | 4.6E-08 | | | | | | | | | | | | | | | | |
| **I4** | 1.4E-05 | 1.0E-04 | 4.7E-03 | 1.3E-02 | | | | | | | | | | | | | | | |
| **I5** | 1.0E-05 | 4.5E-06 | 1.2E-03 | 7.8E-05 | 3.4E-02 | | | | | | | | | | | | | | |
| **I6** | 7.3E-10 | 2.9E-07 | 1.0E-04 | 1.2E-04 | 2.1E-07 | 8.6E-08 | | | | | | | | | | | | | |
| **I7** | 1.2E-03 | 1.9E-05 | 1.0E-06 | 5.3E-06 | 4.4E-08 | 3.0E-06 | 4.8E-02 | | | | | | | | | | | | |
| **I8** | 8.2E-02 | 8.0E-06 | 3.3E-02 | 9.1E-02 | 5.5E-09 | 1.8E-05 | 1.6E-01 | 1.5E-03 | | | | | | | | | | | |
| **I9** | 5.3E-05 | 2.8E-05 | 4.1E-02 | 2.8E-04 | 9.5E-03 | 2.7E-07 | 6.1E-10 | 3.2E-06 | 8.4E-05 | | | | | | | | | | |
| **I10** | 4.2E-06 | 2.1E-07 | 4.0E-05 | 1.5E-04 | 1.3E-08 | 5.7E-12 | 9.7E-06 | 1.2E-07 | 6.0E-06 | 9.0E-05 | | | | | | | | | |
| **I11** | 3.7E-07 | 2.8E-07 | 3.5E-05 | 1.6E-05 | 2.3E-11 | 1.8E-06 | 5.7E-02 | 4.2E-02 | 6.1E-12 | 1.0E-08 | 1.4E-03 | | | | | | | | |
| **I12** | 4.3E-05 | 4.9E-03 | 6.4E-04 | 4.1E-04 | 1.2E-08 | 1.9E-03 | 3.9E-02 | 2.5E+00 | 7.4E-07 | 7.7E-06 | 5.9E-03 | 1.1E-01 | | | | | | | |
| **I13** | 1.6E-04 | 2.1E-04 | 1.8E-06 | 9.3E-08 | 5.6E-10 | 1.5E-05 | 2.1E-04 | 8.2E-03 | 4.7E-11 | 2.1E-04 | 1.6E-04 | 8.2E-04 | 9.1E-06 | | | | | | |
| **M1** | 8.8E-04 | 8.5E-05 | 3.3E-07 | 1.3E-11 | 2.1E-09 | 6.6E-05 | 7.5E-03 | 2.9E-01 | 1.1E-12 | 4.5E-06 | 3.2E-03 | 4.4E-02 | 1.5E-04 | 9.5E-08 | | | | | |
| **M2** | 3.3E-08 | 1.4E-04 | 3.5E-07 | 1.6E-04 | 1.0E-13 | 5.0E-07 | 1.1E-05 | 1.8E-01 | 1.7E-09 | 2.7E-05 | 4.8E-06 | 2.7E-03 | 5.2E-07 | 1.1E-02 | 2.2E-07 | | | | |
| **M3** | 1.9E-04 | 3.1E-09 | 1.3E-10 | 2.7E-06 | 2.5E-07 | 6.3E-06 | 8.4E-07 | 1.4E-02 | 1.9E-03 | 3.3E-05 | 4.8E-07 | 2.3E-03 | 5.1E-03 | 2.3E-07 | 1.9E-03 | 1.0E-04 | | | |
| **S1** | 1.2E-03 | 5.3E-07 | 1.5E-02 | 2.6E-03 | 4.4E-04 | 1.4E-04 | 7.3E-06 | 1.9E-03 | 3.5E-06 | 7.6E-11 | 4.7E-07 | 1.1E-04 | 8.0E-06 | 4.2E-04 | 3.5E-10 | 4.7E-08 | 3.3E-05 | | |
| **S2** | 1.3E-11 | 3.7E-06 | 1.0E-08 | 4.4E-05 | 5.7E-04 | 5.8E-05 | 1.3E-04 | 2.6E-02 | 1.2E-06 | 1.9E-08 | 7.7E-06 | 2.1E-05 | 7.2E-05 | 6.1E-04 | 1.4E-05 | 1.5E-06 | 4.0E-07 | 1.7E-07 | |
| **S3** | 2.6E-04 | 5.6E-05 | 1.2E-01 | 1.7E-03 | 2.2E-02 | 9.4E-04 | 1.8E-17 | 3.2E-08 | 4.8E-03 | 2.3E-05 | 7.8E-13 | 6.1E-07 | 2.9E-09 | 8.0E-12 | 9.0E-10 | 1.4E-04 | 1.1E-05 | 7.4E-05 | 3.8E-02 |

Confusion counts in Fig. 5c. Columns give the predicted classes. Labels 1–3 correspond to output fragments S1–S3.

| True class | Train 1 | Train 2 | Train 3 | Test 1 | Test 2 | Test 3 |
|---|---|---|---|---|---|---|
| **1** | 40 | 1 | 0 | 18 | 0 | 0 |
| **2** | 2 | 43 | 2 | 2 | 22 | 0 |
| **3** | 0 | 0 | 36 | 0 | 0 | 12 |

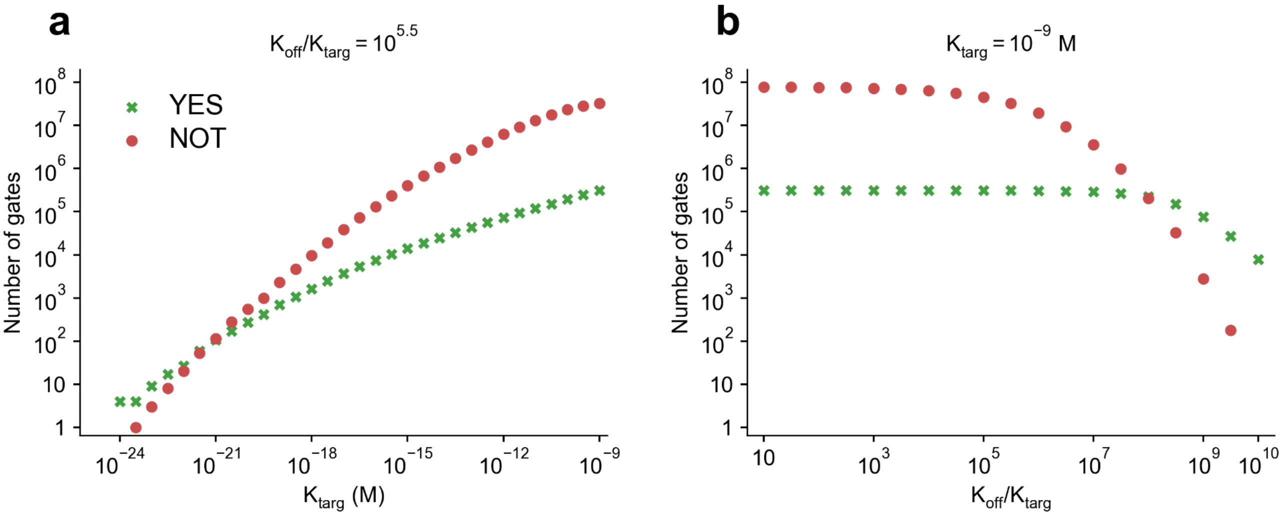


**Figure S1**: dependence of the number of YES and NOT gates, identified using YLPM1 mRNA fragments as the signal oligonucleotide S and miRNAs from the 2656 human miRNA dataset as Q, M, and I, **a)** on the selected dissociation constant threshold for target interactions $K_{targ}$; **b)** on the ratio of threshold constants for off-target and target interactions ($K_{off}/K_{targ}$)

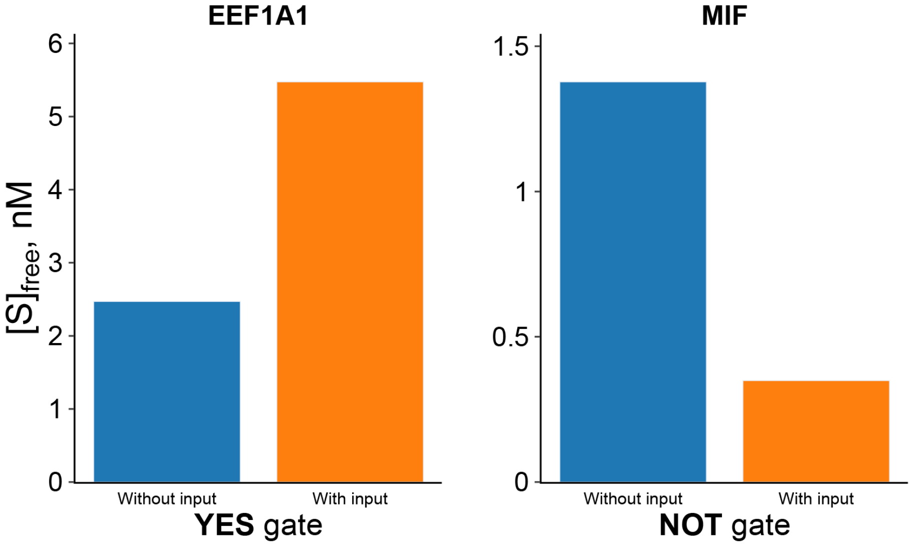


**Figure S2:** logic gates based on miRNA and fragments of mRNA with high estimated transcript abundance (EEF1A1 for YES gate and MIF for NOT gate)

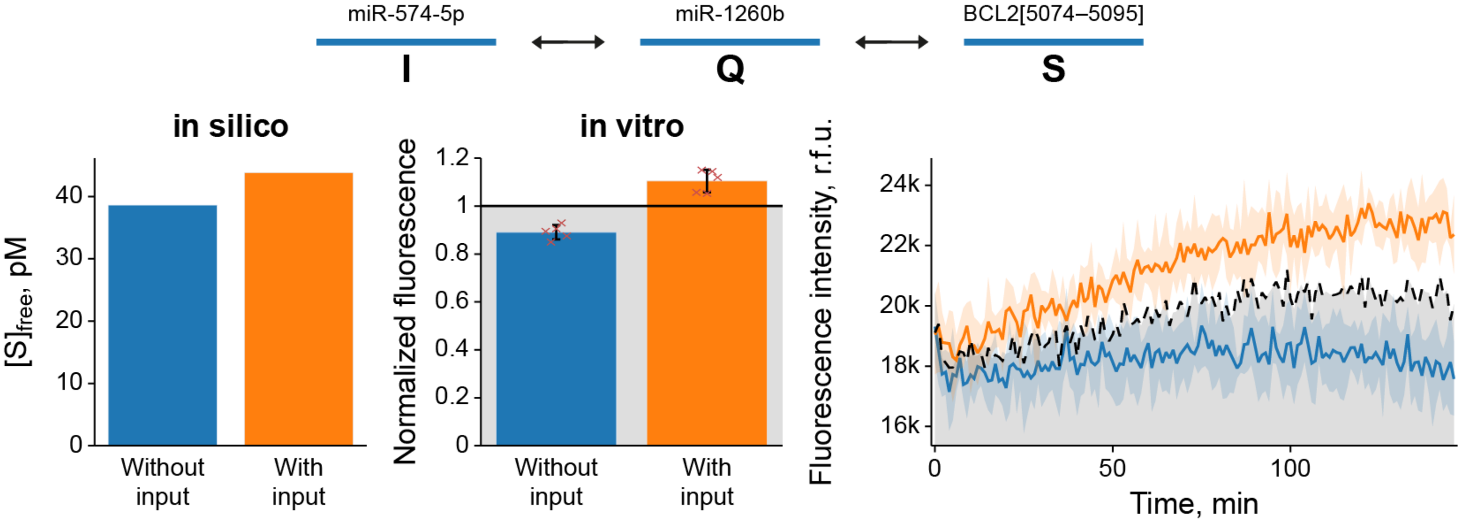


**Figure S3: Alternative YES-gate at [S]= 50 pM, [Q] = 100 pM and [I] = 400 pM**. The equilibrium concentration of S calculated by NUPACK (*in silico*), and the experimentally measured fluorescence values of Cy5-labeled S (*in vitro*) are shown. The final output of the gate is shown at 120 minutes after the start of the measurement. The True/False threshold was determined as an average of the maximum and minimum outputs. The outputs are normalized by the threshold signal. Data are shown in relative fluorescence units (r.f.u.) as mean ± s.d., n = 5 independent samples.

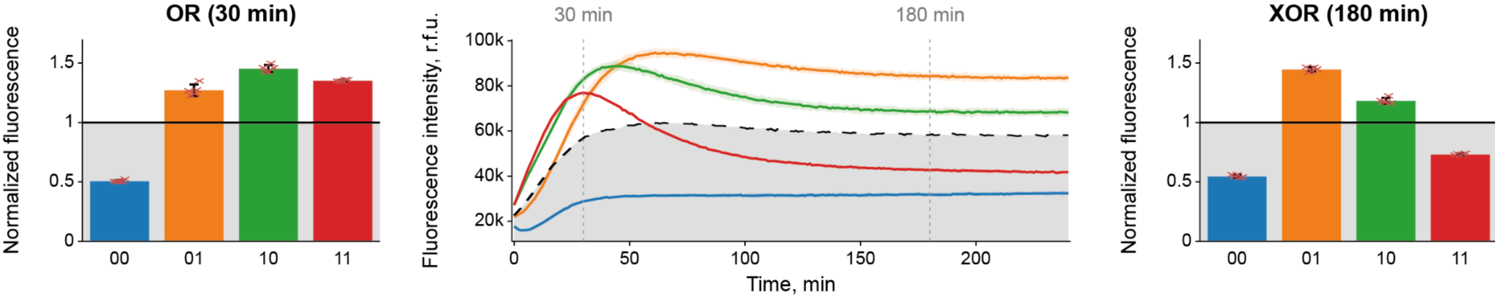


**Figure S4: Time-dependent transition from OR to XOR in the miRNA-based gate shown in Fig. 2f.** At 30 min (left), input combinations 01, 10 and 11 produce signals above the True/False threshold, yielding an OR response. The signal for 11 subsequently falls below the threshold. At 180 min (right), only 01 and 10 remain above the threshold, yielding the intended XOR response. The central panel shows the mean fluorescence of Cy5-labeled S with colored bands indicating 95% confidence intervals. Vertical dotted lines mark the two time points. The dashed black curve shows the threshold, calculated at each time point as the midpoint between the minimum and maximum fluorescence values across all input combinations and replicates. Bars show fluorescence normalized to the corresponding threshold (mean ± s.d., n = 5 independent replicates per input combination).

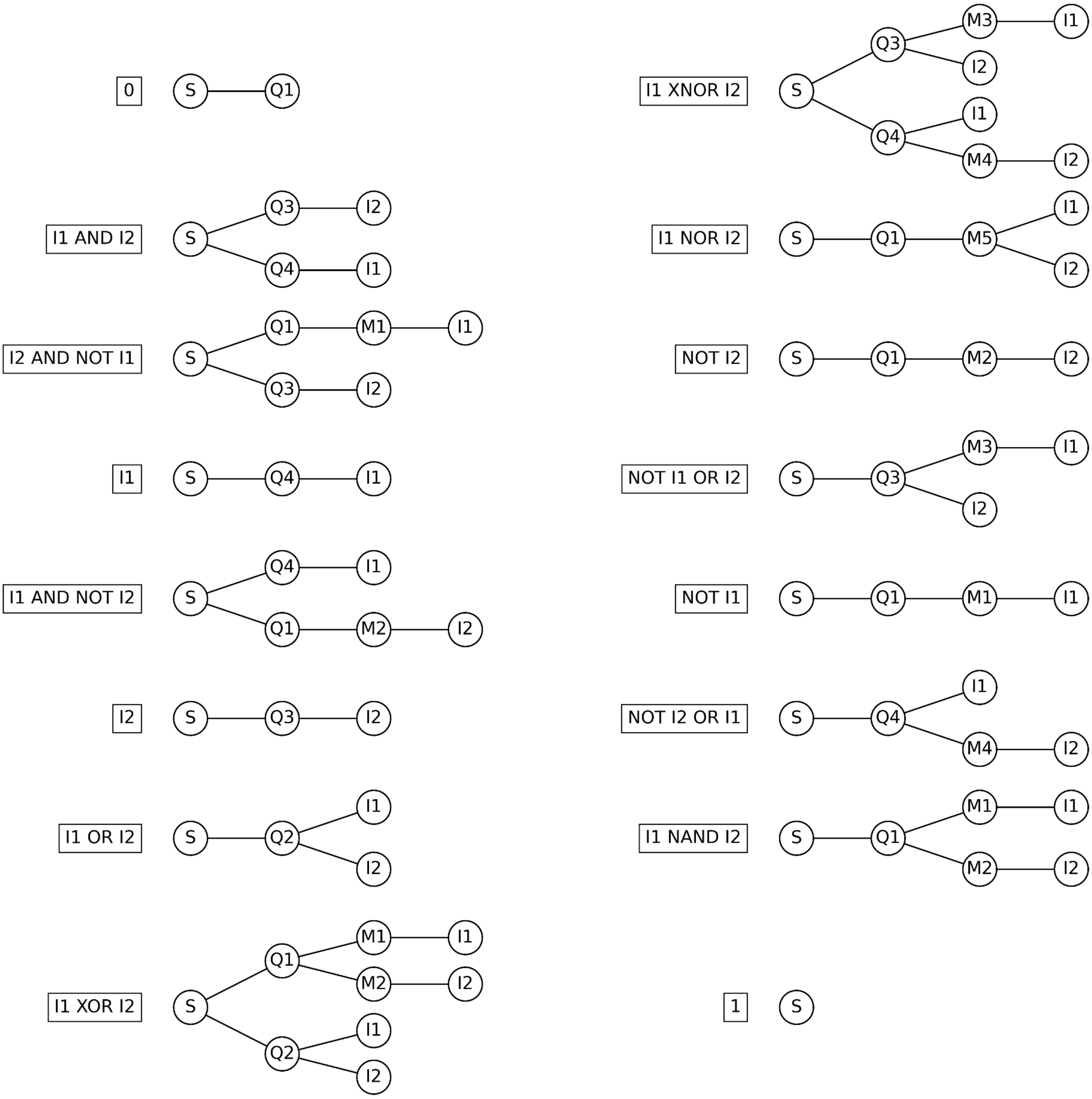


**Figure S5**: Schematic representation of the construction of all 16 possible two-input logic gates via molecular commutation

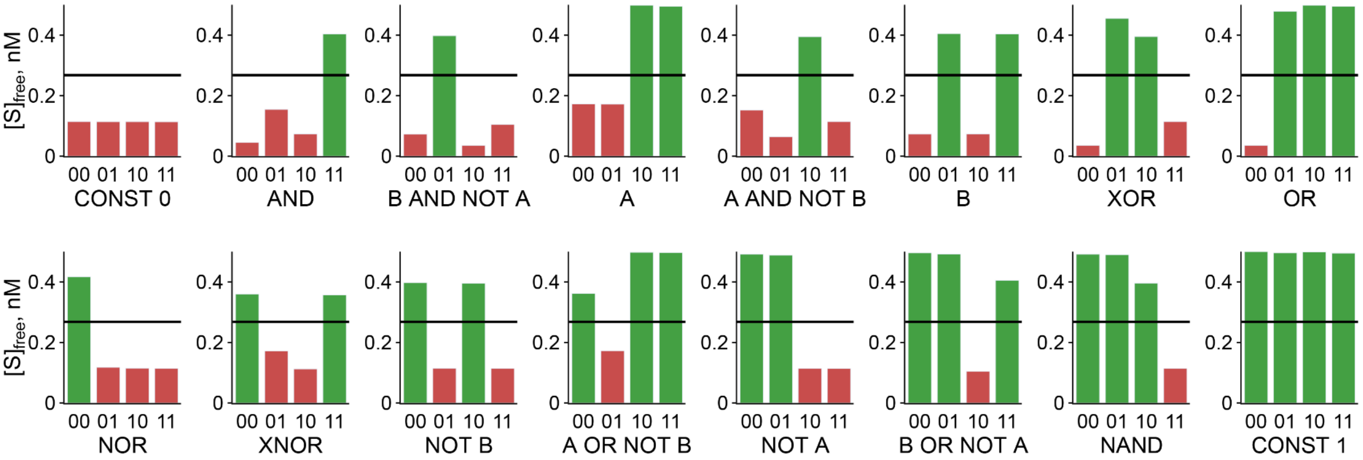


**Figure S6: Simulated responses of all 16 two-input Boolean gates.** The gates from Fig. 3c were simulated in NUPACK allowing complexes of up to three strands (`max_size = 3`). Bars show the equilibrium concentration of the free output strand S for each of the four input combinations. The horizontal line marks the common threshold separating logical 0 (red) from logical 1 (green).

### Supplementary note 2. Interaction topology and logic gates in natural and control RNA networks

#### Sequence libraries and binding affinities

We compared a library of 647 functional human miRNAs (Native) with ten libraries of each of four control types. Random replaced each miRNA with a sequence of the same length, sampling the four nucleotides independently with equal probabilities. To distinguish the effects of nucleotide composition from those of more complex sequence motifs, we generated “Mono”, “Di”, and “Tri” libraries by shuffling each native sequence with uShuffle while preserving its mono-, di-, or trinucleotide counts, respectively. Di and Tri also retained the first and last one or two nucleotides, respectively. We calculated RNA dimer dissociation constants ($K_d$) at 37 °C using NUPACK, as described in Methods. Each library defined an undirected graph with a potential edge for each distinct pair of RNAs.

The predicted affinity distributions for Native and Random had a similar overall shape, but with more Native pairs in the stronger-binding tail (Fig. S7). At a 1 nM cutoff, Native contained 4,884 edges compared with 2,136 ± 136 in Random. At 10 pM, the counts were 1,576 and 400 ± 24, respectively. This enrichment cannot be readily attributed to a higher overall GC content, which was slightly lower in the natural library than in the random controls (48.7% versus 49.9%), or solely to complementarity between miRNAs originating from the same precursor, which accounted for only 7.3% of the interactions with $K_d$ below 10 pM. At the same cutoff, Mono, Di, and Tri retained 907 ± 75, 1,099 ± 54, and 1,198 ± 54 edges, respectively. The increase from Random to Tri accounted for about 68% of the difference between Random and Native.

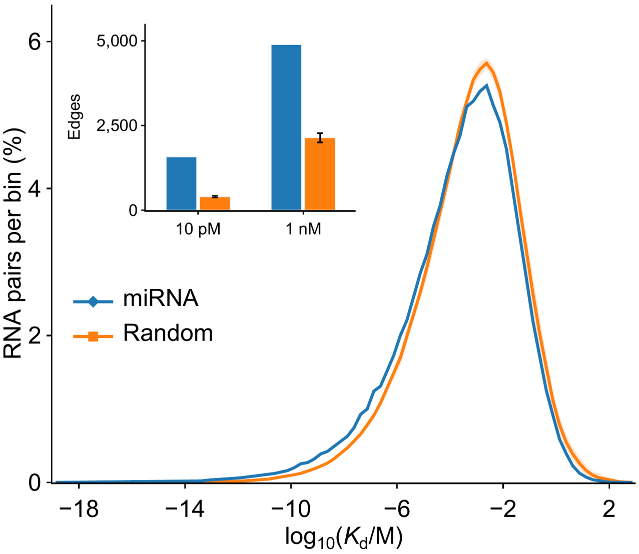


**Fig. S7: Predicted RNA dimer affinities.** The curves show the log-transformed $K_d$ distributions for Native (miRNA) and Random libraries. The inset shows the numbers of interactions with $K_d$ below 10 pM and 1 nM. The Random curve and bars show means across ten libraries, with shading and error bars indicating one SD.

#### Four-step reachability

Four-step reachability ($R_4$) is the fraction of distinct RNA pairs connected by a path of at most four edges. At a common affinity cutoff, Native was more reachable than the controls (Fig. S8a). In Native, $R_4$ reached 50% at 37.5 pM. The corresponding thresholds were 109 ± 17 pM for Tri, 155 ± 20 pM for Di, 225 ± 62 pM for Mono, and 388 ± 100 pM for Random. In contrast, at a matched edge count, Random had higher reachability than Native (Fig. S8b). With 1,576 edges retained, $R_4$ was 33.6% for Native and 51.7 ± 2.4% for Random. The shuffled means were 34.9% for Mono, 33.5% for Di, and 33.0% for Tri. The change in ranking shows that the higher reachability of Native at a common affinity cutoff largely reflects its larger number of strong interactions.

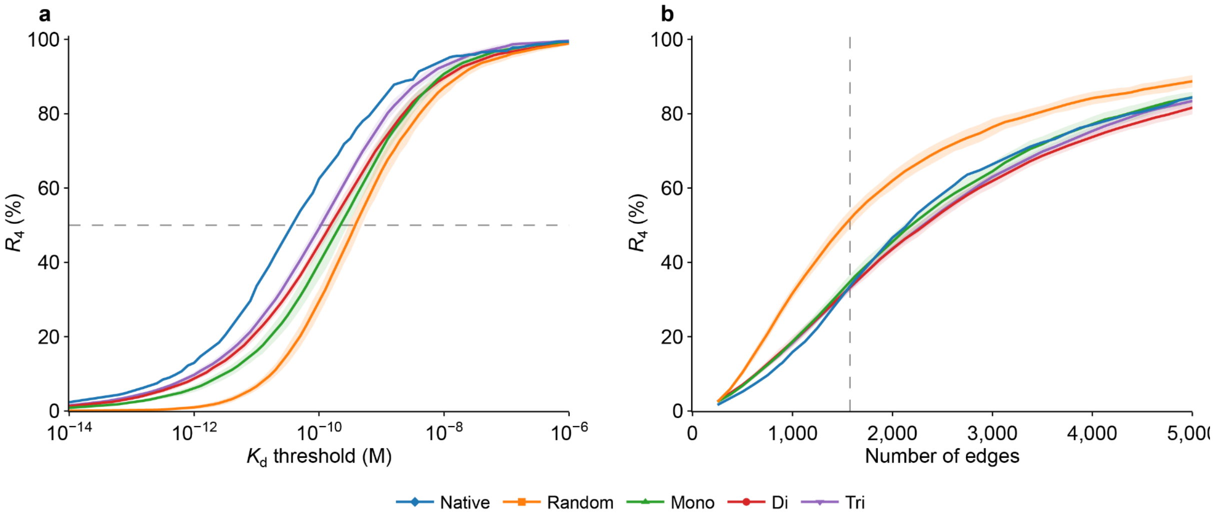


**Fig. S8: Four-step reachability.** (a) $R_4$ as a function of the $K_d$ cutoff. The dashed line marks 50% reachability. (b) $R_4$ as a function of the number of strongest interactions retained. The dashed line marks 1,576 edges. Control curves and shaded bands show means ± one SD across ten libraries per type.

#### Near-bipartite organization and nucleotide composition

We partitioned each graph into two vertex sets using a maximum-cut heuristic, which seeks to maximize the number of edges between the sets. We report the fraction of edges within sets, $B = (|E_{11}| + |E_{22}|)/|E|$, where $E_{11}$ and $E_{22}$ are the two sets of within-part edges and $E$ is the full edge set (a bipartite graph should admit a partition with $B = 0$). With 1,576 edges retained, 65 edges (4.1%) lay within the two parts in Native, compared with 14.7 ± 1.8% in Random (Fig. S9). The mean fractions in Mono, Di, and Tri were 4.4%, 3.8%, and 3.9%, respectively. The low fraction in Mono is consistent with a contribution from the nucleotide composition of individual miRNAs.

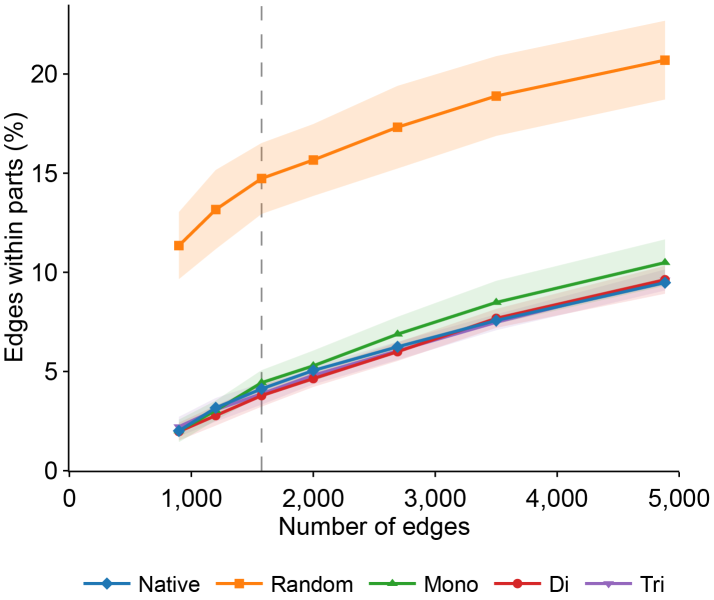


**Fig. S9: Proximity to bipartiteness at matched edge counts.** Fraction of edges within either of the two vertex sets identified by the maximum-cut heuristic. Lower values indicate that fewer edges would have to be removed to make the graph bipartite under this partition. The dashed line marks 1,576 edges. Control curves and shaded bands show means ± one SD across ten libraries per type.

Native sequences showed a greater mean per-sequence G–C imbalance, $|n_G - n_C|/L$, than Random (15.5% versus 11.9%), where $n_G$ and $n_C$ are nucleotide counts and $L$ is the sequence length. The two parts of the largest connected component also differed in pooled nucleotide composition. The difference in G-minus-C content between the two parts was 29.8 percentage points in Native and 21.9 ± 1.3 percentage points in Random.

**Nucleotide composition of the two parts of the largest connected component**

| Library | Part | Number of RNAs | G content | C content |
| --- | --- | --- | --- | --- |
| Native | C-rich | 237 | 19.7% | 30.3% |
| Native | G-rich | 256 | 35.4% | 16.2% |
| Random | C-rich | — | 21.0% | 30.4% |
| Random | G-rich | — | 32.2% | 19.7% |

Frequencies are pooled within each part. Random values are means across ten graphs.

In Native, 82.7% of retained edges joined sequences with opposite signs of $n_G - n_C$, although such pairs made up 36.3% of all possible pairs. This indicates a preference for strong binding between relatively G-rich and C-rich sequences.

**Chordless cycles at matched edge counts**

We counted chordless cycles of lengths three to six in graphs with 1,576 edges. A chordless cycle has no edge between nonconsecutive vertices. Native contained 13 triangles, 27,439 four-cycles, 2,149 five-cycles, and 315,904 six-cycles. The corresponding Random means were 126, 4,713, 9,459, and 115,787. The shuffled groups likewise had more four- and six-cycles and fewer triangles and five-cycles than Random on average (Fig. S10a). The depletion of odd cycles is consistent with the low fraction of within-part edges, since any odd cycle must contain at least one such edge.

We generated 32 rewired versions of each graph to estimate how many cycles were expected given its degrees and G/C composition. The rewiring preserved the degree of each vertex and its number of neighbors in each of three sequence classes ($n_G > n_C$, $n_G = n_C$, and $n_G < n_C$). Each replicate started from the observed graph and used 20 successful double-edge swaps per edge. For each cycle length, enrichment was the observed count divided by the mean count across the 32 rewirings. Native had the greatest four-cycle enrichment, 2.37, compared with 1.27–1.86 across the 40 control libraries (Fig. S10b). Its enrichment ratios for triangles, five-cycles, and six-cycles were 0.55, 0.68, and 0.73, respectively. The excess of four-cycles in Native therefore persists after accounting for vertex degrees and the G/C composition of each vertex’s neighborhood.

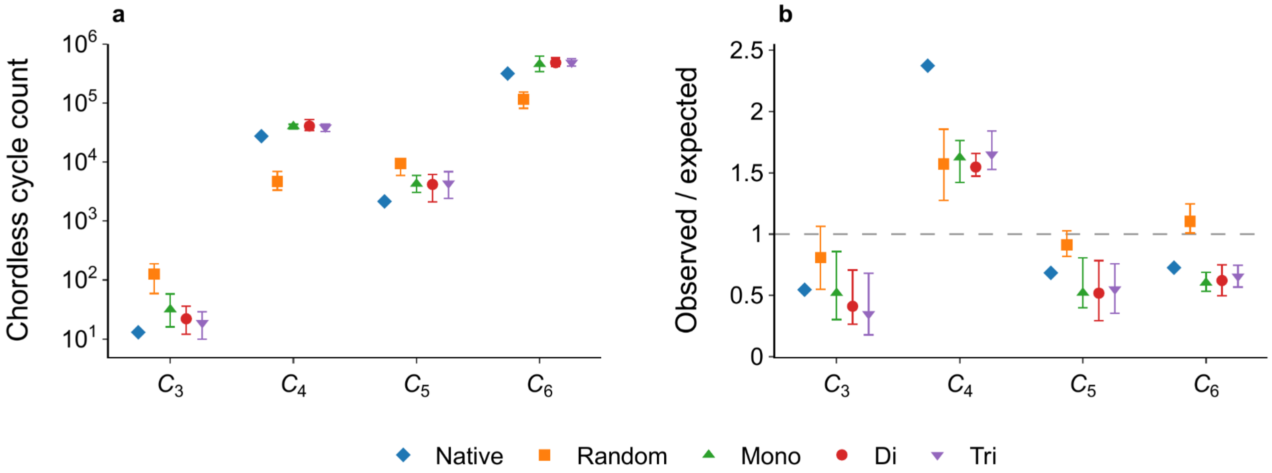


**Fig. S10: Chordless cycles in graphs with 1,576 edges.** (a) Observed counts of cycles of lengths three to six. (b) Observed-to-expected ratios relative to 32 rewirings per graph that preserved degrees and G/C neighbor counts. Markers and bars for each control type show the mean and full range across ten libraries.

#### Candidate YES, NOT, and YES5 gates

We screened each library for YES (S–Q–I), NOT (S–Q–M–I), and YES5 (S–Q–$M_1$–$M_2$–I) architectures. Overlapping 22-nt windows from YLPM1 and BCL2 served as candidate output fragments S. We required $K_d$ < 10 pM for adjacent strands in a chain and $K_d$ > 100 nM for nonadjacent strands. Each distinct assignment of RNAs to gate roles was counted once per transcript if it satisfied the affinity criteria for at least one output fragment. For both transcripts, Native yielded approximately 4, 14, and 29 times the Random mean for YES, NOT, and YES5, respectively. Mean counts rose from Random through Mono, Di, and Tri. Native exceeded every shuffled replicate in all six transcript–gate comparisons and still yielded 18–30% more candidates than the Tri means (Fig. S11).

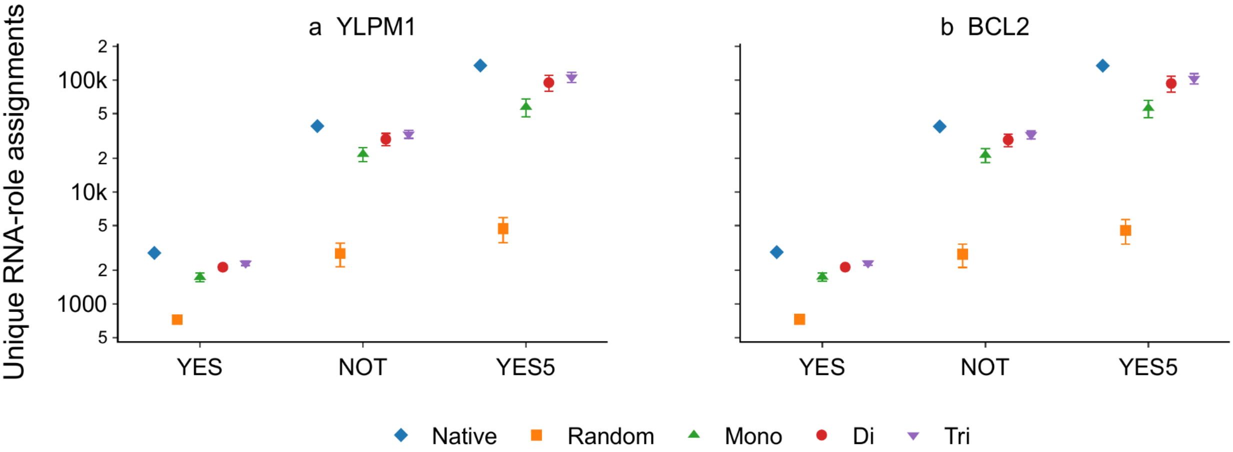


**Fig. S11: Affinity-compatible YES, NOT, and YES5 candidates.** Counts of distinct RNA-role assignments for (a) YLPM1 and (b) BCL2. Control markers and error bars show means ± one SD across ten libraries per type.

#### Candidate counts by transcript and gate

| mRNA | Gate | Native | Random | Mono | Di | Tri |
| --- | --- | ---: | ---: | ---: | ---: | ---: |
| YLPM1 | YES | 2,847 | 723 ± 47 | 1,728 ± 153 | 2,124 ± 108 | 2,302 ± 106 |
| YLPM1 | NOT | 38,697 | 2,810 ± 666 | 21,712 ± 3,098 | 29,515 ± 3,738 | 32,797 ± 2,637 |
| YLPM1 | YES5 | 134,684 | 4,701 ± 1,177 | 57,317 ± 10,434 | 94,577 ± 15,158 | 105,909 ± 10,987 |
| BCL2 | YES | 2,895 | 724 ± 50 | 1,737 ± 143 | 2,127 ± 104 | 2,309 ± 105 |
| BCL2 | NOT | 38,418 | 2,765 ± 654 | 21,326 ± 3,066 | 29,151 ± 3,732 | 32,346 ± 2,597 |
| BCL2 | YES5 | 134,142 | 4,535 ± 1,113 | 55,862 ± 9,755 | 92,937 ± 14,928 | 102,981 ± 10,841 |

Control values are means ± SD across ten libraries, rounded to whole counts.

#### Sets implementing all 16 two-input Boolean functions

We screened 22-nt FTL fragments as in Fig. 3c at $K_{targ}$ = 300 pM and $K_{off}$ = 3 nM. A set passed if it reproduced all 64 truth-table entries with the same inputs and output across functions. We classified each output against the midpoint of the lowest and highest free-output concentrations across the 64 states. The two input orderings were treated as equivalent. Native yielded 113 passing sets (Fig. S12). All ten Random and all ten Mono libraries yielded zero. Two Di and six Tri libraries yielded at least one passing set. The highest control count was 41, in a Tri library.

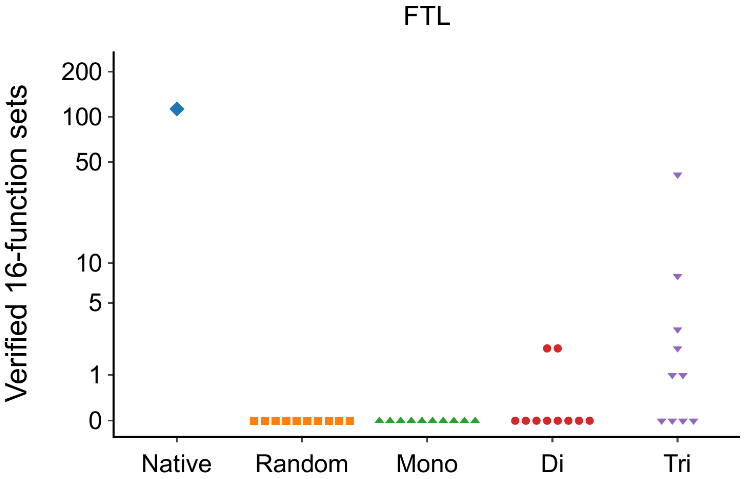


**Fig. S12: FTL sets implementing all 16 two-input Boolean functions.** Each point represents one library. The vertical axis uses a log(count + 1) scale with ticks labelled in the original counts.

#### Relationship between topology and complex responses

Let $c_i$ and $C_i$ denote the free and total equilibrium concentrations of strand *i*, and let $J_{ij} = \partial C_i / \partial (log\ c_j)$. At positive free concentrations, the pairwise dimer mass balances give a symmetric, strictly diagonally dominant $J$, with off-diagonal entries equal to the corresponding heterodimer concentrations. The local response of free S to a change in total I is $c_S(J^{-1})_{SI}$, with all other total concentrations held fixed [1]. In the simple-path expansion of $J^{-1}$, each path of $L$ edges contributes a product of positive edge entries and a positive determinant ratio, multiplied by $(-1)^L$ [2, Theorem 1]. The ideal YES, NOT, and YES5 chains illustrate this rule with paths of two, three, and four edges and corresponding responses of positive, negative, and positive sign. In a bipartite graph, all paths between a given pair of vertices have the same parity. The reversal in the effect of one input across the two levels of the other input, as required for XOR, therefore requires paths of both parities. Their union contains an odd cycle, while the affinities and concentrations determine whether these contributions produce a reversal.

In the XOR architecture used in our work, a two-edge path through the output fragment S connects opposite vertices of an miRNA six-cycle, creating two five-cycles (Fig. S13a). The joint XOR/XNOR architecture used in the 16-function search already contains five-cycles within its miRNA subgraph (Fig. S13b). In an alternative single-quencher XOR architecture, the two inputs and the quencher form a triangle upstream of S (Fig. S13c). The scarcity of triangles motivated the choice of the six-cycle scaffold for the primary XOR design. In that architecture, binding to the mRNA output supplies the additional path that creates the competing routes within a predominantly bipartite miRNA network.

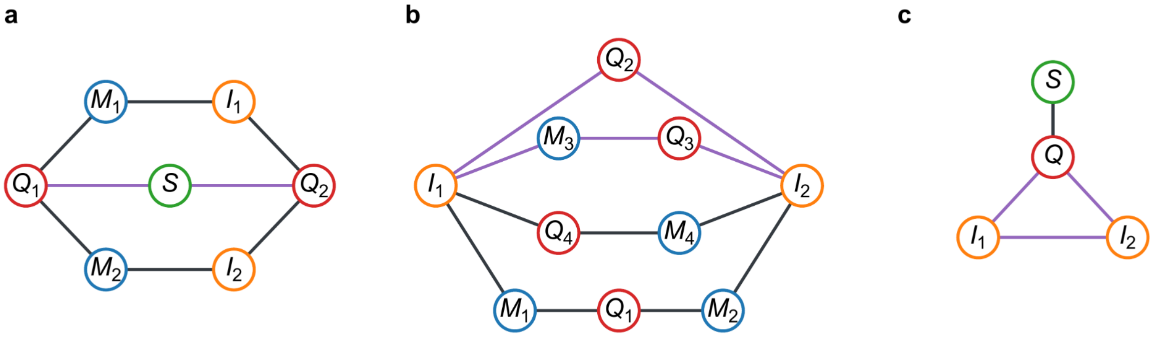


**Fig. S13: Odd cycles in XOR-containing architectures.** (a) A six-cycle of miRNAs with a path through S that creates two five-cycles. (b) The miRNA subgraph of the joint XOR/XNOR architecture, with a highlighted five-cycle. (c) A single-quencher XOR with a triangle upstream of S.
